# Net tension increases bilayer tolerance for lipid number imbalance

**DOI:** 10.64898/2026.12.02.770958

**Authors:** Tyler Reagle, Leon Bergner, Julian P. Wagner, Milka Doktorova

## Abstract

Membrane asymmetry is emerging as a critical modulator of bilayer properties. Differences in the numbers of lipids between the two leaflets in particular can alter membrane structure in dramatic ways. Yet, the extent to which a bilayer can tolerate these effects while preserving its integrity remains unclear. Here, using a combination of molecular dynamics simulations, theory and experiments, we investigate the mechanisms by which lipid number asymmetry can produce instabilities in single-component bilayers. In coarse-grained simulations, we find that the deformation of the bilayer is determined largely by the packing density of the overpopulated leaflet, which becomes more compressed with increasing imbalance and buckles upon reaching a critical threshold. Applying net bilayer tension suppresses this deformation by shifting leaflet packing away from the critical threshold, restoring a flat bilayer morphology. Similarly, in all-atom simulations, net tension can effectively reduce the bilayer torque density, i.e. the propensity of the bilayer to curve, although the effect is limited. These observations naturally raise the question of whether externally applied net tension can enhance the tolerance of a membrane to lipid number imbalance. To test this hypothesis, we use cyclodextrin to extract lipids from the outer leaflet of extruded vesicles, generating liposomes with increasing number asymmetry. By applying net tension via fixed osmotic gradients, we find that positive and negative net tensions have opposite effects on the onset and breakpoint of vesicle solubilization. Using a theoretical model validated by the simulations, we relate the experimental trends to an asymmetry-induced net bilayer tension leading to stretching-dominated bilayer instability at the onset of solubilization and compression-dominated collapse at the breakpoint. Our results thus both demonstrate and mechanistically explain how positive and negative net tensions can increase the tolerance of lipid bilayers to lipid number imbalance.

**STATEMENT OF SIGNIFICANCE:** Lipid membranes have two leaflets that can differ in their composition and relative number of lipid molecules. The number asymmetry in particular can introduce opposing tensions in the leaflets and significantly alter their properties. While predictions about the effects exist from simulations and theory, experimental validation remains challenging. One specific example is the extent to which bilayers can tolerate lipid number imbalance and the resulting elastic stresses. Motivated by observations from molecular dynamics simulations, we find that externally applied net tension can help stabilize experimentally prepared liposomes with increasing number asymmetry. By using simple models, we bridge simulations and theory to mechanistically explain the in vitro results and identify the potential of net tension for modulating the asymmetry effects.

## INTRODUCTION

The innate structure of lipid bilayers, composed of two apposed lipid monolayers or leaflets, grants them the capacity for sidedness.^2^ One determinant of this sidedness is the property of lipid asymmetry, referring to differences in the composition and/or total lipid abundance between the two bilayer leaflets. Since the 1970s it has been known that the plasma membranes (PMs) of red blood cells harbor extensive compositional asymmetry^3,4^ driven by energy-dependent lipid translocation^5^. Recent studies^6,7^ have reiterated this prior finding alongside the suggestion that this feature is conserved across eukaryotic PMs on the basis of conserved transmembrane protein architectures^7,8^. Both the maintenance of this asymmetry as well as its regulated loss have been implicated in a number of biological functions, highlighting their importance for cellular physiology^9-11^. The underlying molecular mechanisms however remain an open, pressing question.

Alongside compositional asymmetry, eukaryotic PMs can also harbor a number asymmetry or imbalance of phospholipids between the exofacial and cytoplasmic leaflets.^6^ Since membranes exist in a closed geometry, the two leaflets are constrained to have similar surface areas. Thus, in the presence of lipid imbalances, the lipids must adapt to these constraints and those in the underfilled leaflet expand laterally relative to those in the overfilled leaflet. This packing asymmetry underlies the accrual of *differential tension* in the bilayer, referring to the difference between the lateral tensions of both leaflets.^12^ In the presence of lipid asymmetry, the bilayer adopts a tendency to minimize its differential tension which can manifest as shape changes^13-15^, re-distribution of certain lipids (such as sterols)^6,14,16^ between leaflets^17^, and modified phase-behaviors^15,18-20^. When such responses are insufficient to mitigate the differential tension incurred by large lipid number imbalances (or are otherwise impeded due to externally-applied constraints), the structural integrity of a bilayer can be compromised.

In molecular dynamics simulations of number-asymmetric lipid bilayers, asymmetry-induced collapse causes the formation of so-called pleats^21^ or micelle-like protrusions^22^ which bulge from the overfilled leaflet. These defects, occurring at threshold number imbalances,^22^ arise as the leaflets attempt to spontaneously pry themselves apart, constituting a breakdown of bilayer structure. In simulated membrane models of eukaryotic PMs, cholesterol redistribution between both leaflets opposes such defects, sustaining bilayer integrity under imposed phospholipid imbalances.^6^ Interestingly however, it is thought that formation of such defects is required for proper release of nascent lipoproteins from the PM.^21^ Likewise, the spontaneous influx of neutral lipids into similar defects underlies the growth of lipid droplets from the endoplasmic reticulum (ER).^23,24^ Consistently, when dedicated regulatory machinery for lipid asymmetry (i.e. flippases and scramblases)^25^ are interrupted in the PM^21^ and ER^26-28^, both processes are impaired. Therefore, both the prevention and triggered formation of leaflet imbalance-induced defects are seemingly important for membrane and lipid homeostasis, illustrating the need for deeper understanding of the mechanics underlying the resulting instabilities.

As mentioned above, the differential tension in the bilayer is intricately related to the surface area constraints applied to the leaflets in the presence of number imbalance. These leaflet-specific constraints are determined by those applied to the surface area of the bilayer itself. For example, in computational studies on the consequences of number asymmetry, including those investigating asymmetry-induced collapse,^22,29^ it is typical to let the bilayer surface area relax under the condition of zero *net* tension, i.e. the sum of the two leaflet tensions. To achieve this condition, a number-asymmetric bilayer is deformed such that its leaflet-specific tensions are equal-but-opposite, yielding a sum of zero. In contrast, as previously emphasized ^30,31^, bilayer surface area constraints generally persist in experimental studies of bilayers due to enclosed volume effects, as in vesicles^32-36^, or from adhesion to a substrate, as in supported bilayers^37-40^. As a result, lipid bilayers in these *in vitro* contexts and in living cells may generally harbor nonzero net tensions, known to influence their phase-behavior^41-43^, shape fluctuations^44^/transitions^34,45,46^, and structural integrity^47-49^. Net tension has also been shown to inhibit proper lipid droplet emergence potentially by impeding the formation of defects resembling those associated with asymmetry-induced bilayer collapse.^50^ Nonetheless, few studies^51,52^ to date have emphasized the interplay of both differential and net tension in asymmetric bilayers. The crux of the emerging problem lies in the fact that such phenomena in *in vitro* systems are commonly used to probe the consequences of lipid asymmetry and test mechanistic hypotheses obtained from simulations which do not account for any accrued net tension.

Here we address the limitations of commonly applied simulation protocols in view of the predicted behavior of experimental systems, and examine the effects of externally applied net tension on the stability of bilayers with lipid number imbalances. We first characterize the response of simulated bilayers to large and small number imbalances, and show that net tension can promote stable flat morphology *in silico*. To test these effects *in vitro*, we measure the cyclodextrin-mediated solubilization of extruded liposomes under a set of fixed osmotic differentials. We find that externally applied positive net tension does indeed protect the liposomes from complete solubilization at high cyclodextrin concentrations, however negative tension is needed to decrease their susceptibility to instabilities at low cyclodextrin-to-lipid ratios. To reconcile these observations, we develop a theoretical model for asymmetry-induced leaflet tensions under the constraint of fixed bilayer area. The model predicts the accrual of net tension at small imbalances which helps explain the *in vitro* findings. We validate the model and its assumption with constrained area simulations, and use the trajectories to test mechanistic hypotheses. We find that differential tension does not depend on the pathway for generating the asymmetry and changes with externally applied net tension due to differences in the area compressibility moduli of the two leaflets. By unifying theory, simulations and experiments, our work demonstrates how net bilayer tension can increase the tolerance of lipid bilayers to lipid number asymmetry.

## METHODS

### I. Theory

When lipid number imbalance is introduced into an initially symmetric bilayer, the asymmetry can be generated by two distinct pathways: i) redistributing a fixed supply of lipids between the bilayer leaflets and ii) adjusting the number of lipids contained in one leaflet while leaving those of the opposite leaflet untouched. For example, the former pathway occurs during pH-driven^13,53^ and osmotically-driven^54^ lipid flip-flop between the leaflets of vesicles. The latter pathway occurs when lipids are inserted into or removed from the accessible leaflets of vesicles via exchange with the external medium^15,53,55-57^. Biochemically, the former pathway corresponds to the activities of lipid flippases/scramblases^58-60^ whereas the latter corresponds to the activities of cyclodextrins or lipid transfer proteins^61-65^. Based on these biochemical analogies, we refer to these generation-pathways as “flipping” and “asymmetric adjustment”, respectively (**Figure 1**).

**Figure 1.**
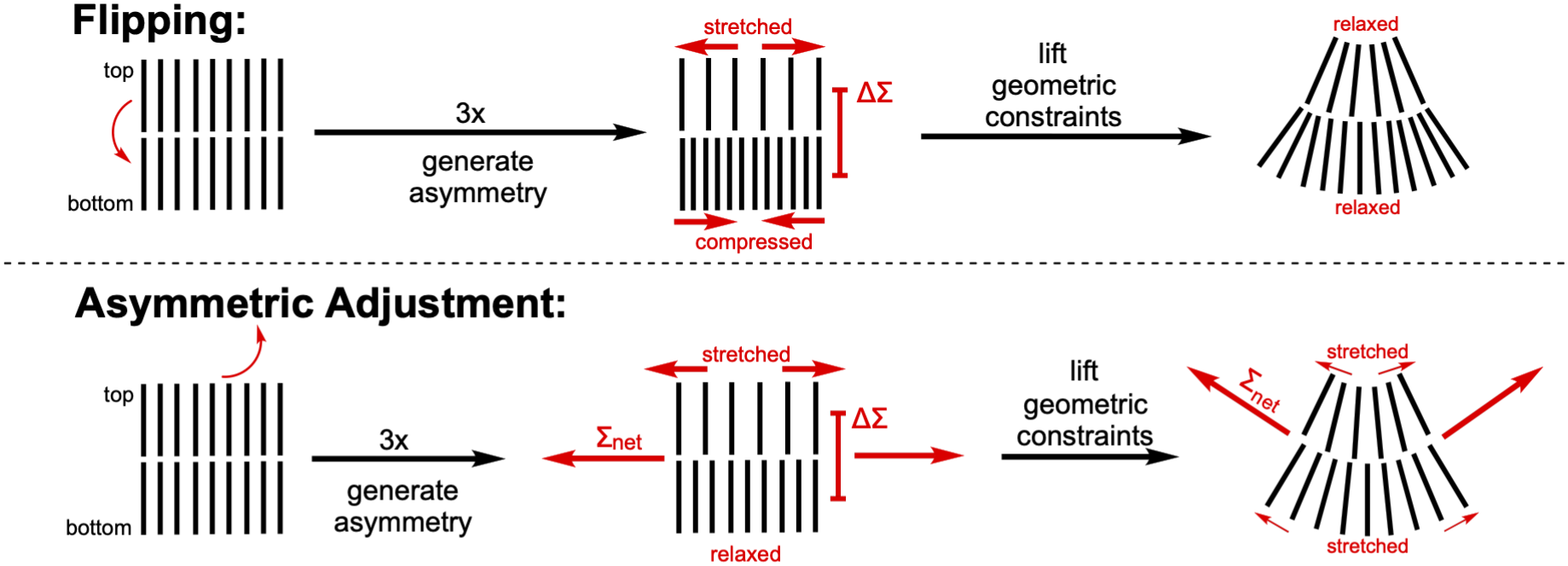
Under the constraints of fixed surface area and planar geometry, generation of lipid number imbalance can incur different mechanical stresses. Introduction of lipid number imbalance into symmetric bilayers by flipping or asymmetric adjustment (see text) results in distinct mechanical stresses, including net and differential tension (*Σ*_*net*_ and *ΔΣ*, respectively). When geometric constraints are removed from number-asymmetric bilayers, they tend to curve to relax their differential tension, though whether their individual leaflet tensions disappear depends on how lipid number imbalance was generated.

In these experimental contexts, it is often assumed that changes to the number difference between leaflets proceed under fixed bilayer surface area. Under this constraint, establishing an equivalent degree of number difference from an initial symmetric condition incurs different mechanical stresses depending upon how the imbalance was generated. Here, we devise two models through which we can account for these mechanical stresses. We consider single-component planar bilayers which can harbor number difference under the constraint of fixed bilayer surface area for the two pathways of flipping and asymmetric adjustment. To match geometries in simulations, bilayers are taken to be flat for each number difference. Experimentally, this choice corresponds to generation of relatively small number difference in large vesicles or planar bilayers, characterized by negligible bilayer curvature, in the absence of observable shape changes.

Our aim is to track the mechanical stresses in such bilayers as their lipid number imbalances are adjusted by both pathways under fixed area and planar geometry constraints. We do so by separately considering two phenomena: i) lipid loss/gain in bilayer leaflets and ii) geometric frustration (**Figure S1**). The first effect, lipid loss/gain in bilayer leaflets, incurs mechanical stress by forcing lipids to adapt their molecular areas as other lipids are added to or removed from the leaflets of an initially symmetric bilayer, pertaining to the fixed surface area constraint. The second effect, geometric frustration, describes the accrual of mechanical stresses when a bilayer is prevented from adopting its preferred geometry as defined by its lipid number imbalance^12^, pertaining to the fixed geometry constraint.

In turns out that, for single-component bilayers, these effects account for the same mechanical stresses. This equivalence can be shown by using separate reference states associated with either of the two phenomena and effectively defining two alternative models (**Figure S1**). For the lipid loss/gain model, the reference state is the symmetric planar bilayer from which an asymmetric bilayer-of-interest was generated. For the geometric frustration model, the reference state is the curved state adopted by an asymmetric bilayer-of-interest when all geometric constraints are lifted. Below we describe the lipid loss/gain model while the derivation of the geometric frustration model can be found in **Section S1** in SI.

We track the lipid number imbalance in a bilayer using the following dimensionless parameter:

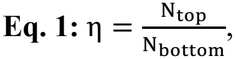

where N_top_ and N_bottom_ are the numbers of lipids in the upper and lower leaflets, respectively, of a simulated bilayer. In a vesicle, N_top_ and N_bottom_ refer to the leaflets accessible to the external and encapsulated solutions, respectively. When η < 1 the top leaflet of the bilayer is underfilled relative to the bottom leaflet and when η > 1 the top leaflet is overfilled relative to the bottom leaflet. We tabulate the mechanical stresses in an asymmetric planar bilayer in terms of η.

For a leaflet x, the incremental area change of lipids due to lipid loss/gain is given by:

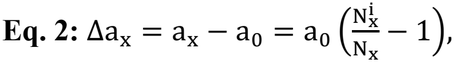

where a_x_ is the actual area-per-lipid in leaflet x, a_0_ is the preferred area-per-lipid, 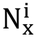 is the number of lipids initially contained in leaflet x, and N_x_ is the number of lipids in leaflet x under a particular η. In the initial state of a symmetric planar bilayer, 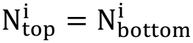 and therefore η = 1. Importantly, the areas a_x_ and a_0_ are those at the neutral surface of leaflet x, i.e. the surface where bending and compression are decoupled. In the initial symmetric state, a_out_ = a_in_ = a_0_ because Δa_x_ = 0. Under equivalent η generated by flipping or asymmetric adjustment, the ratio 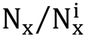 in a given leaflet is subject to different variation depending upon which pathway η is adjusted. In the two sub-sections to follow, we derive pathway-specific expressions for Δa_top_ and Δa_bottom_. Common parameters between both models are labelled with superscripts corresponding to the lipid loss/gain (I) or geometric frustration (II) model (**Section S1**).

#### Lipid flipping

To use **Eq. 2** for obtaining useful expressions for 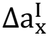 with respect to η, it is convenient to convert between η and the mole fractions of lipids in the top and bottom leaflets of a bilayer (denoted by χ_top_ and χ_bottom_, respectively). Since η = N_top_⁄N_bottom_, it can be shown that:

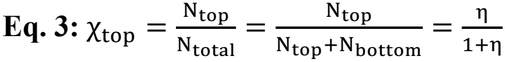

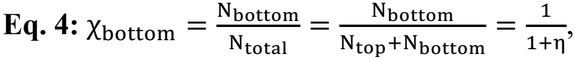

where N_total_ = N_top_ + N_bottom_ is the total number of lipids in the bilayer.

When η is adjusted via flipping, a fixed supply of lipid is re-distributed between the leaflets of the bilayer. This means that the total number of lipids in the bilayer is always equal to that initially contained therein for any η, i.e., 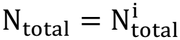 during flipping. Thus, for flipping, **Eq. 2** becomes:

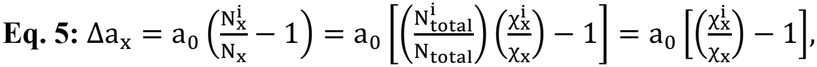

whereby, using definitions of χ_top_ = η⁄(1 + η) and χ_bottom_ = 1⁄(1 + η) from above, Δa_top_ and Δa_bottom_ are given by:

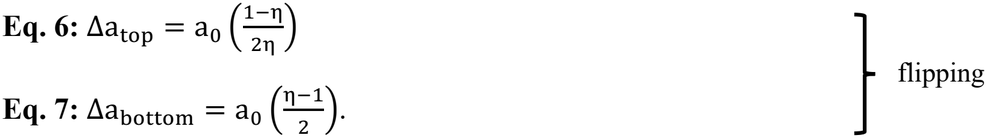

The corresponding leaflet-specific tensions are then:

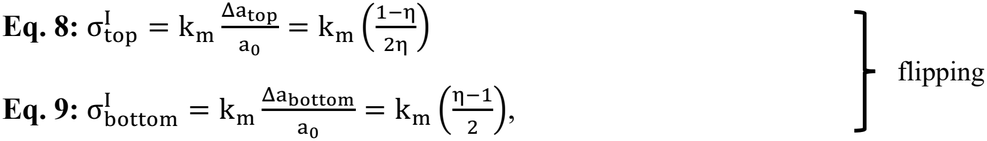

where 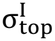 and 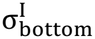 are the tensions of the upper and lower leaflets, respectively, and k_m_ is the area expansion modulus of a single leaflet (<u>m</u>onolayer), assumed to be the same for the two leaflets. The net and differential tension are then given by:

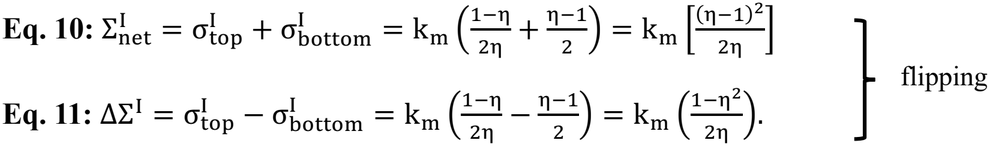

#### Asymmetric adjustment

When η is changed via asymmetric adjustment, lipids are added to or removed from one leaflet while leaving the other leaflet untouched. This means that the total number of lipids contained in the bilayer changes as η is adjusted by this pathway, i.e., 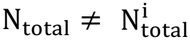. Instead, the number of lipids in the untouched leaflet, e.g. the bottom leaflet, N_bottom_, is fixed such that 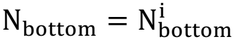 for any η during asymmetric adjustment. Thus, referring to **Eq. 2**, Δa_top_ and Δa_bottom_ are found to be:

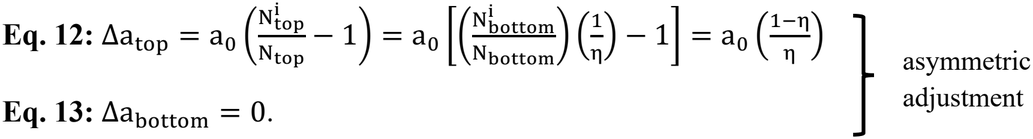

The corresponding leaflet tensions are then:

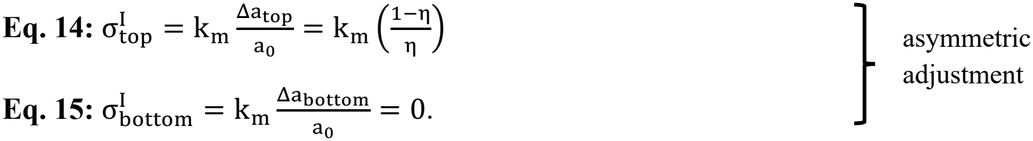

Correspondingly, the net and differential tensions are the same and equal to 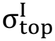:

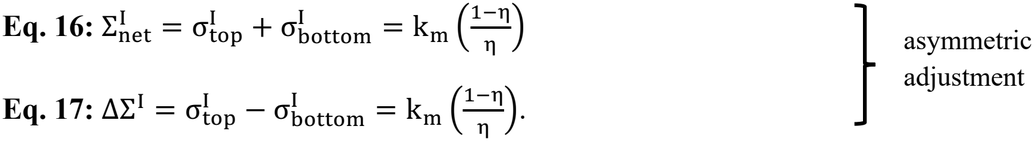

### II. Simulations

#### Systems construction

All systems were constructed using CHARMM-GUI^66-69^. The coarse-grained systems for POPC and DOPC were built with Martini 3^70^, while the coarse-grained systems for DMPC were built using Martini 3 v.2^71^. All systems contained 100 lipids in the bottom leaflet with a varying decreasing number of lipids in the top leaflet, and were simulated at a temperature at which the bilayers were in the fluid state (see **Table 1**). The systems were built with a 40 Å thick water layer above and below the bilayer and with no ions. The all-atom systems for POPC, DOPC and POPE had 100 lipids in the bottom leaflet and 100, 98, 96, 94, 92 or 90 lipids in the top leaflet. They were built with a hydration number of 50 and no ions (**Table 1**).

**Table 1.**
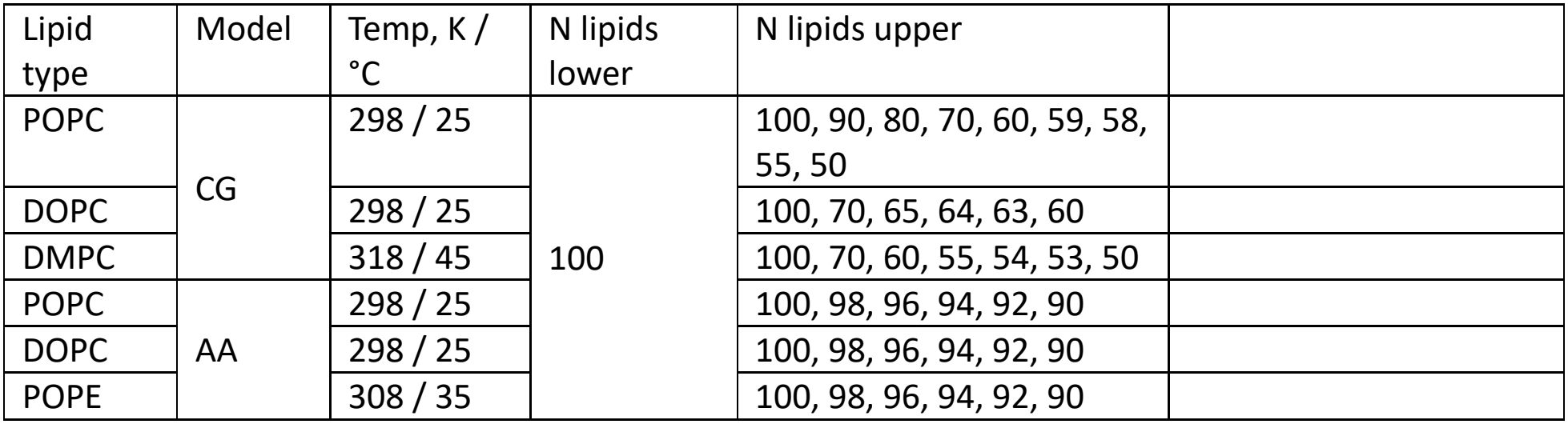
Temperature and number of lipids in the lower and upper leaflets for all simulated coarse-grained (CG) and all-atom (AA) systems.

| Lipid type | Model | Temp, K / °C | N lipids lower | N lipids upper |
|---|---|---|---|---|
| POPC | CG | 298 / 25 | 100 | 100, 90, 80, 70, 60, 59, 58, 55, 50 |
| DOPC |  | 298 / 25 |  | 100, 70, 65, 64, 63, 60 |
| DMPC |  | 318 / 45 |  | 100, 70, 60, 55, 54, 53, 50 |
| POPC | AA | 298 / 25 |  | 100, 98, 96, 94, 92, 90 |
| DOPC |  | 298 / 25 |  | 100, 98, 96, 94, 92, 90 |
| POPE |  | 308 / 35 |  | 100, 98, 96, 94, 92, 90 |

#### Simulation protocol

All simulations were run using either Gromacs 2026.1^72^ or NAMD 2.14^73^. First the CHARMM-GUI 6 step minimization and equilibration protocol was performed, after which a production run was started. Equilibration of the bilayer structure was evaluated with the method from ref^74^ applied on the area per lipid (calculated by dividing the lateral simulation box dimensions by the number of lipids in the leaflet). The total simulation time and time analyzed for each system are shown in **Table S1**.

The coarse-grained systems were run at the temperatures indicated in **Table 1** with a 20 fs timestep. We used the v-rescale thermostat together with the Parrinello-Rahman barostat with an update frequency of nsttcouple = 10 and nstpcouple = 25, respectively. The Verlet-cutoff scheme was used with an inner cutoff of rvdw = 1.1 nm and an outer cutoff of rlist = 1.26 nm.

The all-atom systems were run at the temperatures indicated in **Table 1** with a 2 fs timestep. For the Gromacs runs, we used the v-rescale thermostat and C-rescale barostat with an update frequency of nsttcouple = nstpcouple = 100. The Verlet cutoff scheme was used with an inner cutoff of rvdw = 1.2 nm and an outer cutoff of rlist = 1.2 nm. The coordinates and velocities were output every 100 ps. The NAMD runs used a Langevin thermostat with a damping coefficient of 1 ps^-1^ and a Langevin barostat with a period 50 ps and a decay of 25 ps. Van der Waals interactions were truncated at 12 Å and used the force switching function between 10 and 12 Å with the ‘vdwForceSwitching’ option.

In addition to the regular NPT simulations performed at 0 net tension, we also ran simulations with applied non-zero net tension as summarized in **Table S2**. They were run using the ‘surface-tension’ pcoupltype in Gromacs.

For the all-atom POPC systems with 90 and 100 lipids in the top leaflet we also ran a simulation with fixed simulation box area. First the box of the final frame of the corresponding simulation with no fixed area was scaled to match the average equilibrated box area of the symmetric POPC system. The simulation was then run from this scaled box with a fixed area by setting the xy-compressibility to 0.

#### Lateral pressure profile calculation

To calculate the lateral pressure profile for the all-atom systems, we used the NAMD ‘pressureProfile’ method^75^ with custom scripts to first convert Gromacs .xtc and .trr files into NAMD-readable .dcd files and then custom Matlab scripts to extract the pressure components, calculate the lateral pressure profile and determine the leaflet tensions and torques. From the Gromacs simulations, the coordinates were output into .xtc files while the corresponding velocities were output into .trr files. A python script with the MDAnalysis module was used to convert the .trr velocities into a NAMD-readable .dcd file while also converting the units from the Gromacs standard nm/ps to the NAMD standard Å/ps. Before calculating the pressure profile, the .xtc trajectory was centered on the terminal methyls from each leaflet using a TCL script which outputs a .dcd trajectory. The lateral pressure profile was then calculated as outlined in ref^76^. Due to NAMD not calculating a correct, or even constant, normal pressure, we separately calculate and set the normal pressure on a frame-by-frame basis according to:

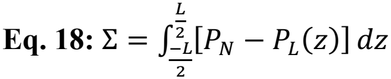

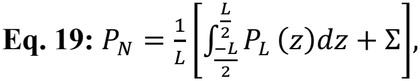

where Σ is the applied bilayer tension, *P*_*N*_ and *P*_*L*_ are the normal and lateral components of the pressure tensor and *L* is the length of the simulation box in the bilayer normal direction. For the fixed area calculation, the value of Σ was instead set as the average net tension measured in the option #Surf*SurfTen using the ‘gmx energy’ command. The leaflet tensions and torques were finally calculated as the zeroth and first moments of the lateral pressure profile, integrated from the bilayer midplane to the edge of the simulation box. This was done on a frame-by-frame basis, resulting in a scalar time series of first and zeroth moments for each leaflet. The mean and standard error of each moment were then determined by block averaging^77^.

#### Thickness

The thickness of each leaflet was determined as the distance between the bilayer midplane and the average z position of the phosphate head groups of the lipids in the leaflet. The midplane was defined as the average z position of all terminal methyl groups of all bilayer lipids and was used as a reference for the leaflet thickness to facilitate direct comparison to the position of the neutral plane (see below). Comparing this definition to that of the midplane being the average of the mean z-positions of the terminal methyl groups in each leaflet separately, we found the maximum difference to be minimal (0.09 Å) for our systems.

#### Area expansion modulus

To determine the bilayer area expansion modulus, *K*_*A*_, we first measured the area per lipid of each applied tension simulation (**Table S2**). *K*_*A*_ was then determined from a linear fit of these values together with the applied tensions according to:

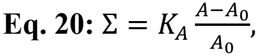

where *A* is the corresponding measured area and *A*_0_ the area at Σ = 0. The linear fit was applied for the tensions -6 to 6 mN/m, where the tension and strain showed a linear relationship (**Figure S2A**). To include all simulated systems, we can also perform a quadratic fit to the full tension series, Σ = *c*_0_+ *c*_1_*ϵ* + *c*_2_*ϵ*^2^ where 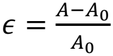. The area expansion modulus is then calculated as 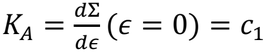 and the two methods give similar values of K_A_ (**Figure S2B**). In both cases the error is calculated using ordinary least squares. For the asymmetric system, where both leaflets are already strained at zero applied net tension, we use logarithmic strain 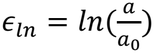 (**Figure S2C**). Using the same quadratic fit as for the symmetric system, we then get the area expansion modulus as a function of strain as 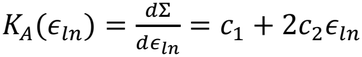. We then define *c*_1_ = *K*_*A*_(0) ≡ *K*_0_ as the area expansion modulus at no applied net tension. For the asymmetric system, this fit is done per leaflet as well as for the whole bilayer.

For systems without the full bilayer tension series, we calculated K_A_ based on area fluctuations according to^78^:

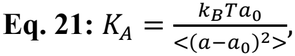

where *a* is the instantaneous while *a*_0_ the equilibrium (i.e. time-averaged) area per lipid, k_B_ the Boltzmann constant and T the temperature. Due to the dependence of *K*_*A*_ on the variance of *a* in the denominator, we used Jackknife blocking to determine the errors^79^.

#### Leaflet neutral plane calculation

To determine the location of the neutral plane in each leaflet, we used the method outlined by Campelo *et al*.^80^ First, we ran a series of simulations with increasing applied net tension using the Gromacs ‘surface-tension’ parameter. This was done for two of the POPC systems: POPC 100/100 and POPC 100/90. For each system, all applied tension simulations were run with applied tension values between -10 and 30 mN/m (**Table S2**). These simulations were started from the final frame of the respective system simulation with no applied tension, with randomized velocities for each trajectory. The simulations were run until sufficient sampling was acquired once the area per lipid was equilibrated (**Table S2**). For each trajectory the corresponding lateral pressure profile σ (z) was calculated as described above. The lateral stretching profile λ (z) was then calculated according to:

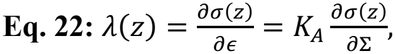

where *ϵ* is the area strain. In the second equality we used Σ = *K*_*A*_*ϵ*.

Numerically, the derivative is determined from a linear interpolation over the tension series. Since the bilayer thins with applied net tension, we had to scale the pressure profiles to ensure we are comparing the same material coordinates for all net tension simulations. Due to the non-uniform thinning of different parts of the bilayer (**Figure S3A**), we found that using the relative area change, which follows the relative thinning of the carbonyl region of the bilayer, to scale the pressure profile for each leaflet gives the best correspondence between the profiles, see **Figure S3B–C**. The corresponding scaled profiles are shown in **Figure S4A–B**. From the lateral stretching profile, the distance z_n_ from the bilayer midplane to the neutral plane of each leaflet can be calculated as:

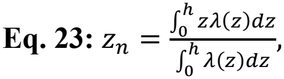

where the integral technically runs from the bilayer midplane to infinity. However, due to the fact that in theory the lateral stretching profile in bulk water should be zero while in practice the stretching profile is noisy in nature, we do two corrections. First, we subtract any systematic offset from zero in bulk water from each leaflet. This is done by subtracting the mean of the stretching profile in the bulk water region, defined as the point from which lipid headgroup density reaches 0% out to the box boundary. Second, we limit the integral for each leaflet to the point where the lipid headgroup density reaches 0.1% of its maximum value (see **Figure S4C**). Errors for the neutral plane location are finally calculated via bootstrapping^77^.

Due to the compositional symmetry of our bilayers, the only contribution to the bilayer torque is the stretching contribution. The torque can thus also be expressed as a function of the leaflet tensions and neutral plane position z_x_ as defined above, according to^81^:

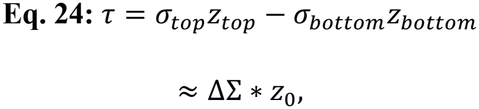

where the last step uses the approximation z_top_ = z_bot_ = z_0_.

### III. Experiments

#### Reagents and solutions

Chloroform (≥99.8%) was purchased from VWR chemicals. Methyl-beta-cyclodextrin (MbCD) was purchased from Sigma-Aldrich and sucrose (ultrapure, 99%) was purchased from Thermo Scientific. Ultrapure water (Millipore Milli-Q) was used for all aqueous solutions and osmolality was checked for selected solutions using an automated freezing point osmometer (Löser). An MbCD stock solution (nominal concentration: 195 g/L or 148.85 mM) was prepared by dissolving the powder in a volumetric flask with ultrapure water overnight before bringing up to the desired volume. Lipid powders for 1-palmitoyl-2-oleoyl-glycero-3-phosphocholine (POPC) and 1-palmitoyl-2-oleoyl-sn-glycero-3-phospho-(1’-rac-glycerol) (POPG) were obtained from Avanti Polar Lipids and dissolved in chloroform to prepare stock solutions. All lipid stock solutions were stored in sealed vials at -20°C until use.

#### Preparation of large unilamellar vesicles (LUVs)

Liposomes were prepared by thin film hydration followed by freeze-thaw and extrusion. All POPC liposomes contained 5 mol% POPG, a negatively charged lipid that has the same gel-to-fluid transition temperature as POPC, to promote unilamellarity.^82^ Lipids dissolved in chloroform were added to a scintillation vial, and the solvent was first evaporated under a gentle nitrogen stream and gentle heating to form a lipid film. Films were further dried overnight under vacuum. The films were rehydrated with a 300 mM sucrose solution for 1 h with occasional vortexing to form multilamellar vesicles (MLVs). Five freeze-thaw cycles were then performed to improve vesicle homogeneity. To obtain unilamellar vesicles of defined size, the MLV suspension was passed 31 times through a mini-extruder (Avanti) assembled with a 100-nm pore diameter polycarbonate filter. The resulting LUVs were stored at room temperature and used within one week.

#### Liposome solubilization by MbCD

Solubilization of LUVs by MbCD was monitored via the decrease in total light scattering intensity using 173° back scattering at 22 °C on a Malvern Zetasizer Ultra (Malvern Panalytical).

Solubilization curves were obtained by titrating MbCD into a constant amount of POPC LUVs (0.168 mM) under a fixed osmotic imbalance. The osmotic gradient (Δ*C*) to achieve the desired osmotic tension (Σ_*osm*_) on the liposomes with 300 mM encapsulated sucrose was calculated using the Young-Laplace equation combined with the van ‘t Hoff relation for osmotic pressure. For a spherical liposome of diameter D,

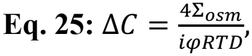

where *R* = 8.314 *J* · *mol*^−1^ · *K*^−1^ (universal gas constant), *T* = 295.15 *K* (22 °C), *D* = 100 *nm* (extrusion pore size), *i* = 1 (van ‘t Hoff index for sucrose and MbCD), and *φ* ≈ 1 (approximation of the osmotic coefficient for both solutes). In practice, the concentration gradient was achieved by adding the appropriate volumes of solutes (sucrose and MbCD) to the outside of the liposomes.

For each measurement, a sample with a total volume of 1 mL was prepared at room temperature by pre-mixing the required volumes of ultrapure water, a sucrose stock solution (1 M) and MbCD in a disposable plastic cuvette before adding the liposomes to a final concentration of 0.168 mM. The mixture was equilibrated for at least 120 s to the set temperature of 22°C in the DLS instrument, and the measurement was performed in the span of ∼5 minutes. No significant changes in the light scattering were observed at later time points (i.e. 30 minutes) indicating that the sample equilibrates within minutes after mixing. The instrument automatically determined the optimal measurement position and attenuator setting for each sample using the automatic settings feature in ZS Xplorer software (Malvern Panalytical) before data acquisition. Each sample was measured in technical triplicate (three consecutive measurements) without removal from the instrument. Data from a technical triplicate was averaged per replicate and three independent replicates were performed (n = 3).

Total light scattering was normalized to the first data point without any MbCD for each replicate, averaged and then fitted to a Boltzmann sigmoid following ref^15^, with the upper and lower plateaus fixed at 1 and 0, respectively:

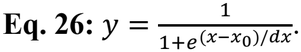

The *breakpoint* was defined as the intersection between the tangent at the inflection point of the sigmoid and the baseline (lower plateau) while the *onset* was defined as the intersection between the tangent at the inflection point of the sigmoid and the upper plateau (see **Figure S5A**).

## RESULTS AND DISCUSSION

### Critical lipid packing density determines onset of asymmetry-induced instabilities in simulations

Increasing amounts of lipid number imbalance between the two leaflets in a bilayer can lead to bilayer instabilities and collapse^6,21,22^. To investigate the mechanisms of this response and how it relates to lipid structure, we built single-component coarse-grained bilayers with systematically increasing number asymmetry (**Table 1**). The asymmetry was generated by keeping the number of lipids in the bottom leaflet fixed while gradually decreasing the number of lipids in the top leaflet. The bilayers were simulated at fixed temperature and pressure, allowing the bilayer lateral area to relax (**Figure S6**), and the packing density of the lipids in the bottom leaflet (with unchanged number of lipids) was analyzed as a function of number imbalance (**Figure 2A**). We compared bilayers made of three different lipids: a fully saturated DMPC lipid with two myristoyl (14:0) chains, a mono-unsaturated POPC lipid with a palmitoyl (16:0) and an oleoyl (18:1) chain and a di-unsaturated DOPC lipid with two oleoyl chains.

**Figure 2.**
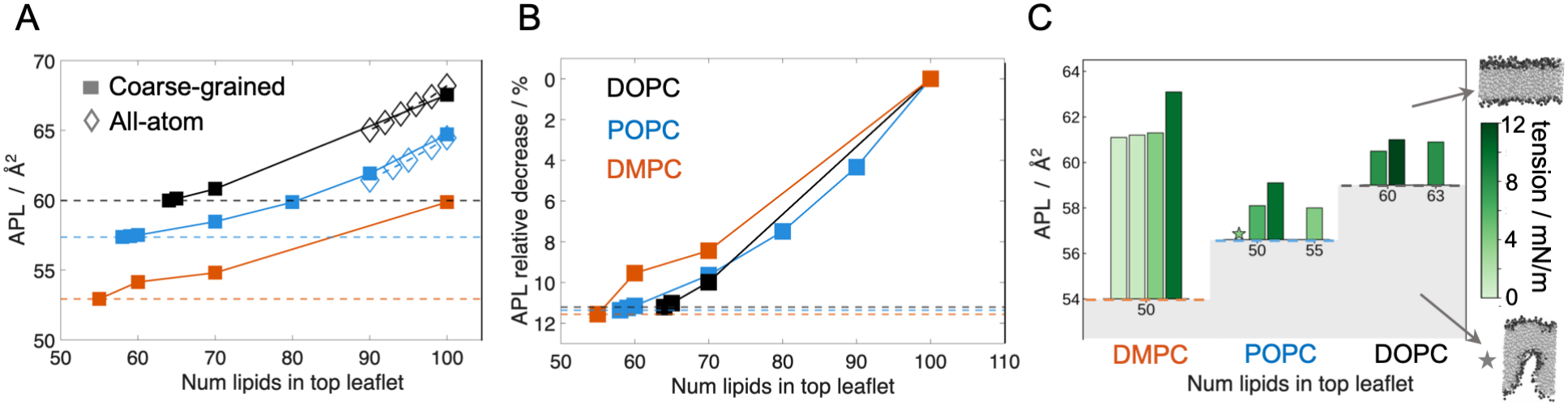
Large number imbalances induce bilayer instabilities which can be eliminated by externally applied net bilayer tension. (A) Bottom leaflet area per lipid (APL) for POPC (blue), DOPC (black) and DMPC (red). All systems have 100 lipids in the bottom leaflet and a variable amount in the top leaflet as indicated on the x-axis. Filled squares and open diamonds show coarse-grained and all-atom systems, respectively. Dashed lines indicate the critical APL observed before buckling in each coarse-grained system. (B) Percent decrease of the bottom leaflet APL relative to the number-symmetric bilayer for each coarse-grained system. (C) Bottom leaflet APL for different applied net tensions to the coarse-grained systems that otherwise buckle (**Table S2**). Star indicates a system which breaks even with applied net tension, indicating that there is a minimum net tension required to prevent buckling. Note that the DMPC system starts with 50 lipids in the top leaflet, but applying net tension induces flip-flop apart from preventing buckling. The flip-flop results in these systems having 46 lipids in the top leaflet when applying 2 mN/m tension, and 47 lipids in the top leaflet in all other cases. All reported values are means from blocking, their uncertainties are listed in **Tables S1–S2**.

As shown in **Figure 2A**, even though the three bilayers had very different initial packing densities in their corresponding symmetric fully balanced states (59.9±0.01, 64.7±0.03, 67.5±0.01 Å^2^ for DMPC, POPC and DOPC respectively), the area per lipid (APL) in the overfilled bottom leaflet decreased in a consistent manner upon removal of lipids from the top leaflet. This decrease continued up to a point beyond which an instability was observed in the form of buckling of the bottom leaflet (dashed line in **Figure 2**). At this threshold the leaflet areas of the three bilayers were 52.9±0.01, 57.3±0.01 and 60.0±0.01 for DMPC, POPC and DOPC respectively, which we reasoned constitute critical APLs that define the limits of physical compression of the lipids in the leaflets. Interestingly, for all bilayers this critical APL corresponded to 11% decrease in the initial APL (**Figure 2B**), in quantitative agreement with previous coarse-grained simulations of planar bilayers^22^.

To compare these results to experimental measurements, we examined the changes in lipid order parameter profiles reported previously in DMPC bilayers from NMR under conditions of decreasing hydration^83^. As the level of hydration in the sample goes down, the bilayers become more compressed while retaining their lamellar state as evidenced by the preservation of the characteristic shape of the order parameter profiles while the order in the plateau region increases. Following ref^84^, we estimated the corresponding areas per lipid from the experimental data (see **Section S2** in SI) and found that at the most compressed state (corresponding to 3% hydration) the area per lipid for DMPC at 45°C was ∼53.5 Å^2^, in excellent agreement with the critical APL in our simulations (52.9±0.01 Å^2^ right before buckling, **Figure 2A, Table S1**). Similarly, estimates of the area per lipid at which POPC and DOPC monolayers have been observed to buckle at 24°C in Langmuir trough measurements fall in the range 55–60 Å^2^,^85,86^ which is also in line with our results (**Figure 2A, Table S1**). Backed by experimental data, the simulations are thus consistent with the notion that the lipids in a leaflet can be compressed up to a certain point beyond which the compression becomes physically prohibitive likely due to steric hindrance. Once an overfilled leaflet reaches this critical threshold, it buckles, forming the characteristic defects described above and relaxing lipid compression by increasing leaflet surface area.

### Net bilayer tension stabilizes simulated bilayers with large and small lipid imbalances

Since the onset of instability in the simulations appeared to be related to the critical APL, we reasoned that increasing the leaflet APL above this threshold should act to stabilize the bilayer and prevent the transition to buckling. One way to effectively decrease the packing density of the lipids (and increase APL) is by applying net bilayer tension. We therefore took bilayers of each lipid composition that would normally buckle and simulated them instead under applied positive net tension (**Table S2**). As we had predicted, in most cases the bilayers retained a stable flat morphology and did not show any signs of instability (**Figure 2C**). The minimum amount of net tension needed to bring the APL above the critical threshold increased with increasing number imbalance (**Figure 2C, Table S2**), consistent with the accumulated larger amount of differential stress. These results thus demonstrate that in the simulated bilayers, large lipid imbalances lead to instabilities due to surpassing a critical compression threshold of the overfilled leaflet, and that net tension can help the leaflet overcome this threshold rescuing the bilayer from breaking.

As shown previously, relatively small lipid imbalances increase the tendency of the bilayer to curve^87,88^ which could explain the deformations observed in giant vesicles in response to outer leaflet lipid extraction or deposition^15,53,55-57^. Since net tension can rescue bilayers from instabilities induced by large lipid imbalances (**Figure 2C**), we hypothesized that it can also stabilize bilayers at small imbalances by decreasing their tendency to curve. To test this, we simulated the DOPC and POPC bilayers in all-atom representation with number asymmetries ranging from 0 to 10%. The changes in the bottom leaflet APL matched closely those in the coarse-grained simulations (**Figure 2A**) and we saw the expected increases with number imbalance in both differential stress (**Figure 3A**) and bilayer torque density (**Figure 3B**) which quantifies the tendency of the bilayer to curve. We then took the POPC bilayers at 0 and 10% imbalance and simulated them under increasing amounts of net tension (**Figures 3C, Table S2**). While the bilayer torque density did not change in the symmetric fully-balanced bilayer, it decreased in magnitude in the imbalanced bilayer (**Figure 3C**). Interestingly, this decrease was not monotonic and the effect dampened after ∼20 mN/m at which point the bilayer torque plateaued at ∼26% of its tension-free value (**Table S3**). These observations indicate that net tension can indeed decrease the bilayer tendency to curve in the presence of relatively small number asymmetry even though it cannot fully restore the bilayer preference for flat morphology.

**Figure 3.**
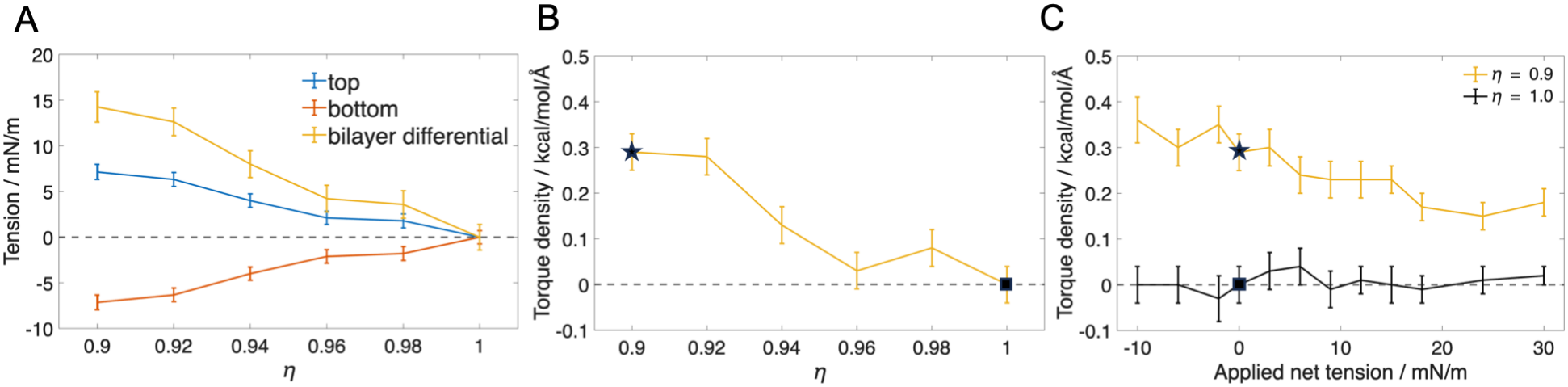
Relatively small lipid imbalances increase the bilayer tendency to curve while externally applied net tension can partially decrease this effect. (A) Individual leaflet tensions and bilayer differential tension as a function of number imbalance *η* = *N*_*top*_⁄*N*_*bottom*_ (**Eq. 1**) for all-atom POPC bilayers without applied net tension. (B) Bilayer torque density *τ* as a function of number imbalance for the same systems as in (A). (C) Bilayer torque density *τ* as a function of increasing applied net tension on the all-atom POPC bilayer with 90 lipids in the top leaflet (yellow). For reference, in black is bilayer torque density as a function of increasing net tension for the symmetric POPC system with 100 lipids in the top and bottom leaflets. The square and star indicate the corresponding systems in (B).

### Net tension rescues liposomes from full solubilization in vitro

Our simulation results indicate that net tension can increase the tolerance of bilayers for lipid number imbalance *in silico*. To test this experimentally, we measured the solubilization of extruded large unilamellar vesicles (LUVs) by single-sided lipid extraction via methyl-β-cyclodextrin (MbCD). For that, we made POPC LUVs doped with 5 mol% POPG to ensure the vesicles are unilamellar after extrusion^82^, and mixed them with increasing amounts of MbCD. As shown previously^15,89^, when the concentration of MbCD is initially increased, the intensity of light scattered by the LUVs remains relatively constant, indicating that the concentration and sizes of LUVs do not change. In this regime of a titration, lipids are extracted from the outer leaflets of intact vesicles, generating number imbalance where LUV outer leaflets are underfilled relative to their inner leaflets (**Figure 4A**). As MbCD is increased, so does the number imbalance in the LUVs. At a threshold MbCD concentration however, the amount of light scattered by the vesicles begins to rapidly decrease, a point that represents the *onset* of the MbCD-mediated vesicle solubilization (**Figures 4A–B**). As MbCD is further increased, the scattered light continues to decrease as vesicles gradually get dissolved during the solubilization transition. Eventually, once enough MbCD is added, no excess light is scattered compared to the baseline, indicating complexation of all lipid by added MbCD, referred to as the *breakpoint* of a titration (**Figures 4A–B**). The onset and breakpoint of a titration represent characteristic discontinuities in MbCD-lipid phase space that contain information on the tolerance of LUVs to lipid number imbalances at low and high MbCD-to-lipid ratios, respectively.

**Figure 4.**
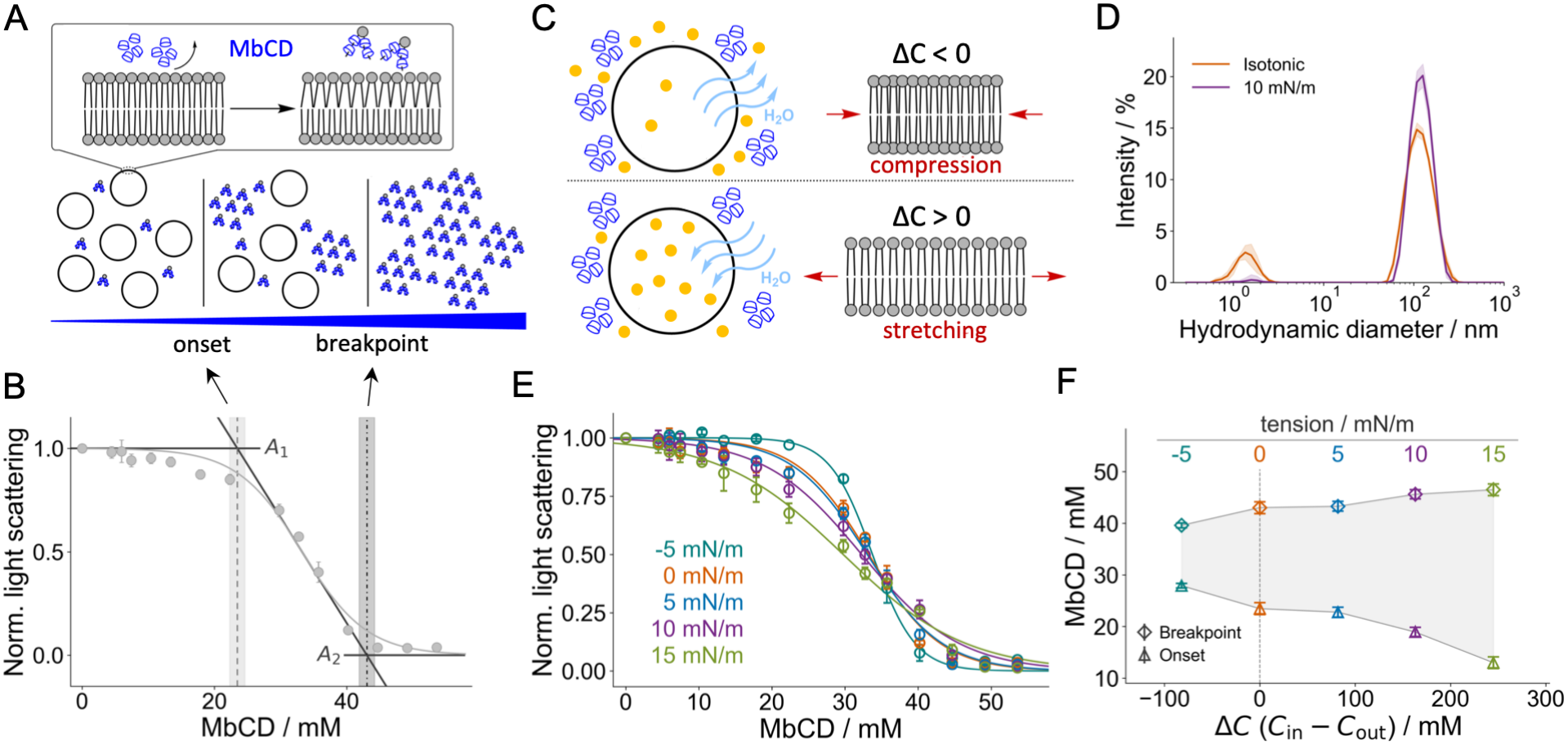
Externally applied net bilayer tension increases the tolerance of extruded liposomes to lipid number imbalance in vitro. (A) Schematic illustrating the interactions between lipids and MbCD leading to liposome solubilization as defined by the onset and breakpoint MbCD concentrations. (B) Overlay of solubilization curves fitted to a Boltzmann sigmoid with fixed plateaus (A_1_ = 1, A_2_ = 0) as a function of MbCD concentration under different tonicity conditions. Data shown as mean ± SD where n ≥ 3. (C) Schematic illustrating the use of balancing osmolytes (sucrose) to induce net negative bilayer tension and compression during hypertonic deflation or net positive bilayer tension and stretching during hypotonic inflation. (D) Intensity-based size distribution obtained by DLS of LUVs subjected to 40.2 mM MbCD under isotonic or hypotonic (10 mN/m) conditions (see Methods). The curves represent the mean of four replicates with the standard deviation shown as shaded area. As approximations for the viscosity (η_exp_) and refractive index (n_exp_) of the dispersant, literature values^1^ for sucrose solutions were interpolated to the relevant concentrations (300 mM and 137 mM) and corrected to 22°C. Values used were η_exp_ = 1.269 mPa·s and n_exp_ = 1.35 for the isotonic and η_exp_ = 1.081 mPa·s and n_exp_ = 1.34 for the hypotonic condition. (E) Overlay of solubilization curves fitted to a Boltzmann sigmoid with fixed plateaus (A_1_ = 1, A_2_ = 0) as a function of MbCD concentration under different tonicity conditions. Data shown as mean ± SD where n ≥ 3. (F) Breakpoint and onset concentrations (see **Figure S5**) plotted against osmotic differential (ΔC). The grey shaded region between onset and breakpoint indicates the solubilization transition region characterized by gradual changes in total light scattering. Error bars represent SE from the sigmoid fit.

Because a titration involves increasing MbCD concentrations in the external solution outside of the enclosed LUVs, generation of lipid number imbalance by MbCD in water is coupled to an osmotic pressure gradient across the samples. If MbCD is the only osmolyte present in the mixture, the LUVs experience varying amounts of osmotically-imposed negative net tensions as externally-added MbCD deflates the vesicles under increasingly hypertonic conditions. To control for this effect, the concentration of a balancing osmolyte can be adjusted in the external solution during the MbCD titration (**Figure 4C**). This approach was applied previously^15^ to study MbCD-mediated generation of number imbalance under isotonic conditions with minimal osmotic tensions.

To examine how the solubilization transition is affected by fixed osmotic tensions, we prepared the LUVs in a sucrose solution and adjusted the osmolarity of the external medium (see Methods). This allowed for control over the osmotic difference between the inside and outside of the vesicles so that at each MbCD concentration we could apply a fixed positive or negative osmotic tension (see Methods). Using DLS we first noticed that at higher MbCD concentrations at which the LUVs were partially solubilized under isotonic conditions, more vesicles remained intact when 10 mN/m osmotic tension was applied to the bilayer (**Figure 4D**). We then measured the changes in total light scattered from the sample over the full range of MbCD concentrations at -5, 5, 10 and 15 mN/m osmotic tension (**Figures 4E**). To compare the shifts in the solubility curves we quantified the onset and breakpoint of solubility (**Figure S5**). The results showed that the amount of MbCD required to fully solubilize the LUVs (i.e. at the breakpoint), shifted to higher values with increasing net tension (**Figure 4F**). This observation reflects a decrease in the chemical activity of lipids in the outer leaflets of LUVs at titration breakpoints, which can be estimated from the data (see Supplemental Material, **Eq. S21** and **Table S4**). Interpreted through prior models relating the chemical potential of lipids to their areal strain^15,90^, our findings show that increasing osmotic tension enhances LUV survival to states harboring larger APL at titration breakpoints (**Eq. S22** and **Table S4**). The experimental results are thus consistent with increased stability of the liposomes at high CD-to-lipid ratios necessitating more MbCD to dissolve them completely.

### Differential stress is accompanied by net bilayer tension in experiments

Interestingly, the onset of solubility showed an opposite trend relative to the breakpoint, indicating that less MbCD was needed to destabilize the LUVs at higher applied net tensions (**Figure 4F**). In this regime the vesicles are exposed to relatively low amounts of MbCD and we therefore reasoned that they must be experiencing relatively small lipid imbalances more in line with the conditions in our all-atom simulations. In the simulations however we found that positive net tension opposed asymmetry-induced buckling (**Figure 2C**) and curbed the bilayer tendency to curve (**Figure 3C**).

One difference between the simulations and experiments is that *in silico* the bilayers were simulated at vanishing net tension and were free to relax their area to accommodate that condition (**Figure S6**). In contrast, in experiments the closed vesicle geometry is predicted to constrain the ability of the bilayer to change its area freely^30,31^, allowing persistence of non-vanishing net tension. To examine the effects of this constraint, we derived a model for the tensions in the two leaflets at relatively small lipid imbalances assuming fixed lateral bilayer area and flat morphology (see Methods). We first showed that for single-component bilayers, the area frustration penalized by the leaflet compressibility moduli describes essentially the same stresses as the geometric frustration arising from the inability of the bilayer to curve (see Methods, **Figure S1, Section S1**).

We derived expressions for two separate cases depending on how the lipid number imbalance is generated: that of asymmetric (single-sided) lipid extraction as in the experiments (**Eqs. 14–15**), and that of lipid redistribution or flip-flop (**Eqs. 8–9**), as illustrated in **Figure 1**. The predicted changes in leaflet and bilayer tension with number imbalance are shown in **Figure 5** (solid and dashed color lines).

**Figure 5.**
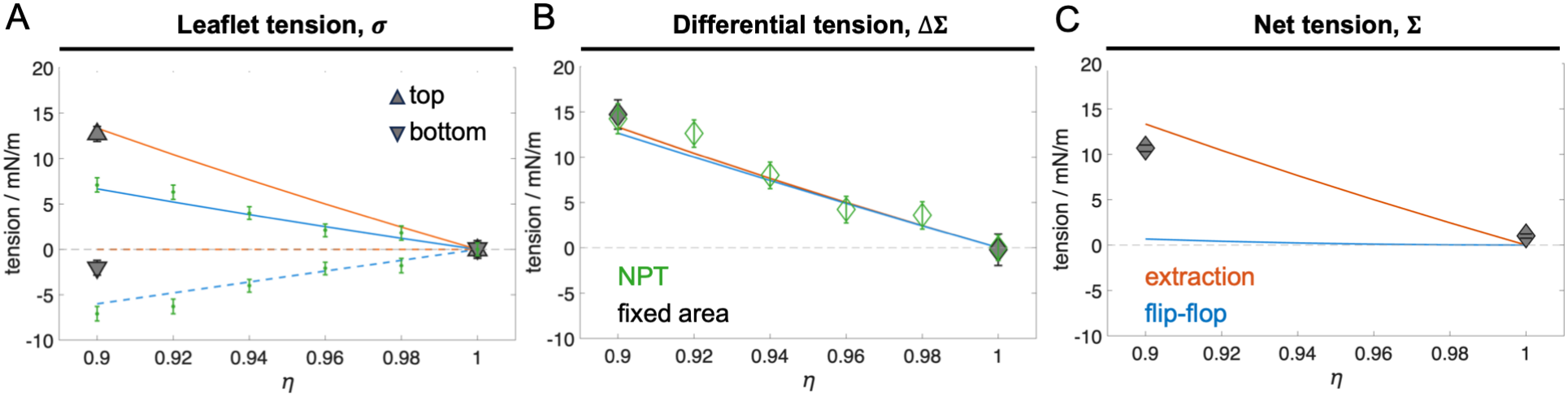
Lipid number imbalance can induce net bilayer tension under a fixed bilayer area constraint. (A) Predicted leaflet tensions from **Eqs. 8–9** and **14–15** for the flip-flop model (blue) and the asymmetric extraction model (red) as a function of number imbalance using K_A_ = 240 mN/m. Top and bottom leaflet tensions shown with solid and dashed lines respectively. Indicated is also the measured leaflet tensions in the fixed area POPC simulations for the top (upward triangle) and bottom (downward triangle) leaflets as well as the leaflet tensions for the NPT POPC simulations in green. (B) Predicted differential tension for the flip-flop model (blue) and the asymmetric extraction model (red) as a function of number imbalance using K_A_ = 240 mN/m. The diamond markers show the measured differential tension from the POPC NPT simulations (green) and from the POPC fixed-area simulations (black). (C) Predicted net bilayer tension for the flip-flop model (blue) and the asymmetric extraction model (red) as a function of number imbalance using K_A_ = 240 mN/m. The diamond markers show the measured net tension from the POPC fixed-area simulations. For all panels, the reported simulation values are means and standard errors from blocking.

In the case of lipid flip-flop the two leaflet tensions are similar in magnitude and opposite in sign, consistent with the simultaneous and equal gain of lipids in one leaflet and loss of lipids in the other (**Figure 5A**). The resulting differential bilayer tension thus increases with number imbalance (**Figure 5B**) while the net tension stays close to zero (**Figure 5C**). Interestingly, the model predicts that single-sided lipid extraction leads to the accumulation of asymmetric stresses in the two leaflets, with only the underfilled leaflet accumulating larger positive tension while the overfilled leaflet maintains zero tension (**Figure 5A**). This is due to the fact that the packing density in the bottom leaflet which retains the same number of lipids as the imbalance is generated, remains constant under the fixed area constraint, thus removing the contribution of area frustration to the tension in that leaflet. Correspondingly, the differential and net tensions upon single-sided lipid extraction are the same, and very similar to the differential tension accrued from lipid flip-flop (**Eqs. 16–17, Figure 5B–C**).

We first checked how these theoretical predictions compare to our simulations. The derivations included the implicit assumption that the bilayer stays flat obviating the need for any corrections of the computational results due to the use of periodic boundary conditions. We found that the leaflet tensions from the NPT trajectories matched closely those predicted from the flip-flop model (**Figure 5A**). This is not surprising since, like in the simulations, the flip-flop model captures equally opposing packing changes in the two leaflets in the absence of significant bilayer net tension (**Figure 5C**). The differential tension from the simulations showed correspondingly good agreement with both models (**Figure 5B**). These results underscore that a constructed molecular model of an asymmetric bilayer does not have a well-defined reference state and cannot unambiguously be associated with a particular pathway for generation of the asymmetry.

One difference between the theory and simulations that did not seem to affect the agreement between the two is the lateral bilayer area which is assumed fixed in the former but allowed to relax in the latter. Indeed, for relatively small imbalances as the ones in our all-atom systems, we found that the fixed area constraint is expected to have only minimal effect on the differential tension (see **Section S4**). To further confirm this, we performed additional simulations of the POPC bilayers with 0 and 10 % imbalance in which we constrained the bilayer area to the average area obtained from the symmetric fully balanced bilayer. As expected, the differential tension in these simulations stayed, within error, the same as in the corresponding NPT trajectories (**Figure 5B, Table S3**), consistent with our calculations (**Section S4**).

The fixed area simulations allowed us to further test the drastically different leaflet tensions predicted from the asymmetric adjustment model. Consistent with the model, we found a significant positive tension in the underfilled top leaflet and small (although not completely vanishing) negative tension in the overpopulated bottom leaflet (**Figure 5A**). These asymmetric stresses resulted in a large positive net bilayer tension as predicted by the theory (**Figure 5C**). These observations confirm that lipid number imbalance generated by lipid adjustment in only one leaflet does indeed lead to the accumulation of net tension when the bilayer area is fixed. They also show how the accrual of asymmetry-induced net tension is independent from differential stress which remains the same regardless of how the asymmetry was generated (**Figure 5B**).

Validated by the simulations, the theoretical predictions suggest that faced with the inability to adjust their lateral area, liposomes subjected to number imbalances via single-sided lipid extraction would quickly develop large positive tension in their outer leaflet that would grow faster than the compression in the inner leaflet (**Figure 5A**). Within the regime of small imbalances, this outer leaflet tension could easily become the primary determinant of the critical— in this case, stretching—threshold for developing instabilities such as bilayer poration^48,91^. Additional external positive net tension would act to decrease this threshold further which can explain the decrease of the onset of solubility with tension in our data (**Figure 4F**). At the same time, compressing the bilayer via negative net tension would be predicted to have the opposite effect: it would counterbalance the stretching of the outer leaflet and increase the onset of solubility to higher MbCD concentrations which is indeed what we see when we incubate the liposomes with MbCD at -5 mN/m applied osmotic tension (**Figure 4F**).

These results provide mechanistic insights that allow us to interpret the opposite effects of externally applied net tension on the onset and breakpoint of solubility *in vitro* (**Figure 4F**). Once the critical (stretching) threshold is reached at the onset of the MbCD-mediated solubilization transition, LUVs may respond by opening transient pores that allow bulk outflow of their encapsulated solutions, relaxing their surface area constraints. As the amount of MbCD increases further past the onset, the state of the resealed bilayers may approach the vanishing net tension condition of our simulations where the compression of inner leaflets dominate instabilities from number imbalance. From that point on, positive net tension has a stabilizing effect on the vesicles and pushes the solubility breakpoint to higher MbCD concentrations. Our experimental observations are therefore consistent with stretching-dominated bilayer instability at the onset of solubility and compression-dominated bilayer instability at the breakpoint. Importantly, this mechanistic explanation requires that relaxation of bilayer surface area frustration via net tension-driven outflux of water through transient pores occurs faster than relaxation of differential tension via interleaflet lipid exchange along potential pore-rims.

### Correspondence between theory and simulations informs on the mechanisms of imbalance-induced stress

The agreement between the simulation results and theoretical predictions indicates that the differential stress stored in a bilayer is decoupled from any accrued (asymmetry-induced) net tension and inherent to the given lipid number imbalance. We therefore decided to turn to the simulations and further investigate the dependence of differential stress on lipid intrinsic area and shape. For that, we simulated increasingly imbalanced POPE bilayers which have a markedly different spontaneous curvature than POPC^92^, and compared the resulting leaflet and differential stresses to those of POPC and DOPC. First, we found that the results for DOPC matched closely those for POPC and agreed well with the theory, confirming that the differential stress from number imbalance does not depend on the initial area per lipid (**Figure 6A, Table S2**). Interestingly, the differential stress for POPE deviated significantly from those of POPC and DOPC and did not match the theoretical predictions, even though the bilayer compressibility moduli K_A_ measured for the three bilayers from the simulations were all around 240 mN/m (**Table S6**). Instead, the POPE simulation data agreed with the theoretical models only when using a higher K_A_ of 340 mN/m (**Figure 6B**). This disagreement may reflect limitations of the simulation protocols, e.g. the fluctuation-based method for POPC showed a lower K_A_ than the tension series approach (**Table S6**), or may point to oversimplification of the theory which does not account for lipid spontaneous curvature. Overall, these results confirm that differential stress does not depend on intrinsic APL but the effect of lipid shape requires further investigation.

**Figure 6.**
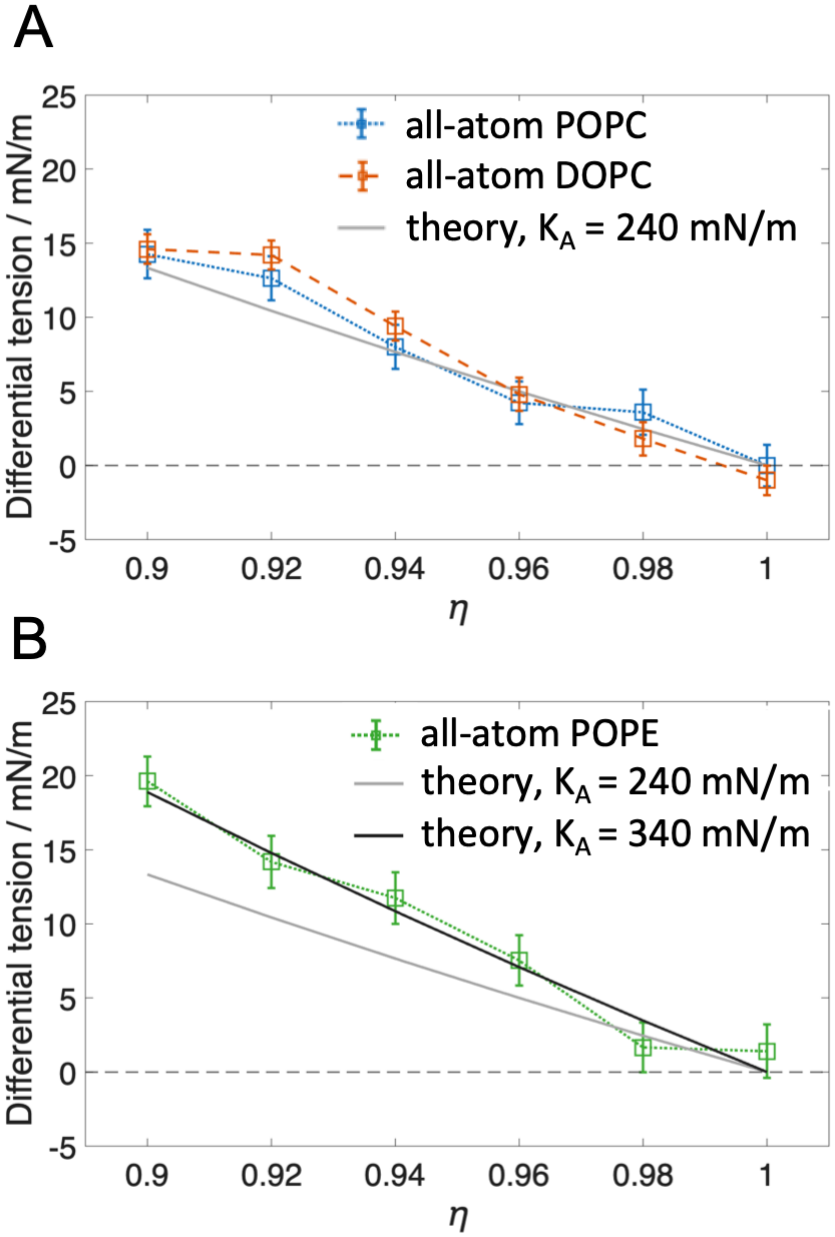
Differential stress induced by modest number imbalances does not depend on initial lipid packing but may be affected by lipid shape. (A) Mean measured differential tension from the simulations (all-atom) with standard error from blocking and predicted differential tension (theory) as a function of number imbalance *η* for the all-atom POPC systems. The predicted differential tension was calculated using an area expansion modulus K_A_ = 240 mN/m. (B) Mean measured differential tension from the simulations (all-atom) with standard error from blocking and predicted differential tension (theory) as a function of number imbalance for the all-atom POPE systems. Note that the theory does not accurately predict the differential tension at number imbalances *η* ≤ **0. 96** using K_A_ = 240 mN/m that was measured from the trajectory (**Table S6**), but does match well using a higher K_A_ = 340 mN/m.

Since differential stress is directly related to bilayer torque density (**Eq. 24**), we then wondered if we could identify a possible mechanism for the incomplete ability of net tension to restore the preference of the bilayer for flat morphology (**Figure 3C**). We first decided to check for potential changes in the position of the neutral plane (**Eq. 24**). To estimate the neutral plane position in each bilayer leaflet, we computed the bilayer stretching profile and took its derivative with respect to net tension (see Methods and **Figures S4A**). We found that in the fully balanced symmetric POPC bilayer the neutral plane was at around +/-15.5 Å in the top/bottom leaflet which is ∼2–3Å higher than two thirds of the leaflet thickness, a definition often used to approximate the position of the neutral plane in symmetric bilayers (**Figure 7A, Table S5**). Interestingly, in the same POPC bilayer but with 90 lipids in the top leaflet, the neutral plane did not shift its position and remained at ∼15.7 Å (stretching profile) or ∼13 Å (leaflet thickness definition) from the bilayer midplane in either leaflet (**Figure 7A, Table S5**). We obtained a similar result, 14.2 +/-2.5 Å, by estimating the position of the neutral plane directly from the differential stress and bilayer torque density from the simulations (**Eq. 24, Table S5**). The lack of change in the neutral plane position with number imbalance could be explained by the relatively small thickness changes (<0.6 Å) at the modest imbalances examined in these systems (**Figure S7A**). In contrast, net bilayer tension thins the leaflets significantly (up to 2 Å at 15 mN/m, **Figure S7B–C**) which is consistent with a predicted shift of the neutral plane towards the bilayer midplane by both the thickness definition and **Eq. 24** (**Table S5**). However, our current set of simulations do not allow us to directly test this prediction or connect it to the observed plateauing of the bilayer torque density.

**Figure 7.**
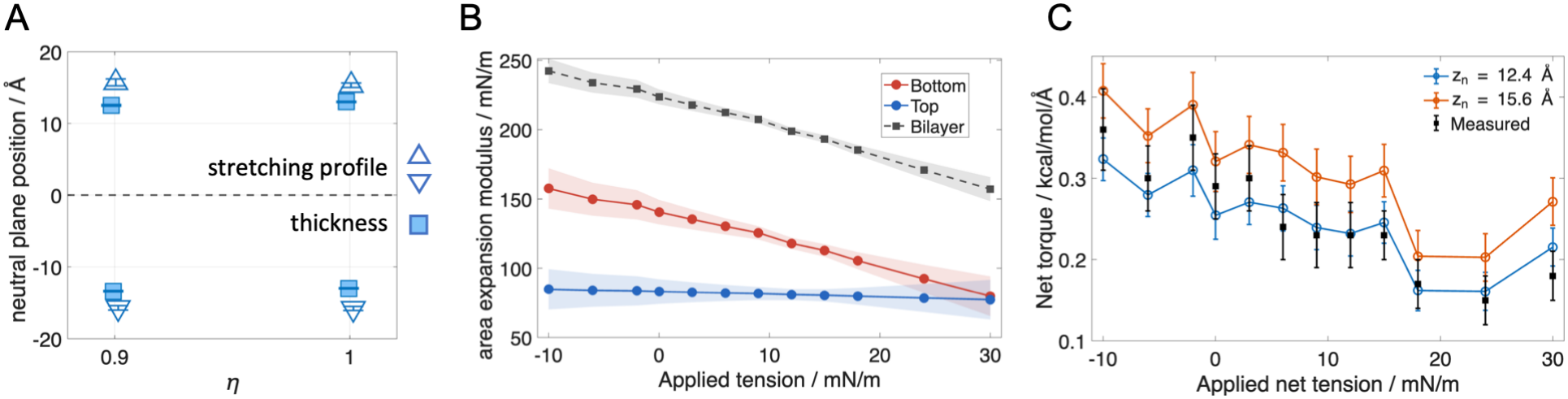
Differences in the elastic properties of the two leaflets can explain the effect of net tension on bilayer torque density. (A) Neutral plane location of the top and bottom leaflet for the POPC systems with 100 and 90 lipids in the top leaflet, respectively. As a filled blue square is the neutral plane calculated as 2/3 of the leaflet thickness, in empty blue triangle is the neutral plane as measured from the lateral stretching profile (**Figure S3, Table S6**). Note that number imbalance alone does not change the location of the neutral plane. (B) The leaflet and bilayer area expansion moduli as a function of tension with one standard deviation error bands calculated from ordinary least squares (see Methods and **Figure S2C**). (C) Net bilayer torque as a function of applied net tension calculated either directly from the simulations (black) or from **Eq. 24** using Δ*Σ* from the simulations and a constant neutral plane position z_n_. The neutral plane position is calculated at 0 applied net tension either from the zeroth and first moments of the pressure profile using **Eq. 24** (blue), or from the stretching profile (red).

We then turned to the bilayer differential tension ΔΣ. Externally applied net tension changes the bilayer surface area and since each leaflet is constrained to occupy equal surface area at the midplane, this amounts to uniform areal strains introduced into both leaflets. The area expansion moduli, k_m_, of the leaflets determine the effective tension that they experience at a given externally applied areal strain. If the two leaflets have the same k_m_, then applying uniform areal strains in both leaflets would lead to equivalent adjustment of their respective tensions, with no change in the tension difference ΔΣ. For instance, we see that ΔΣ remains constant with applied net tension in the fully balanced POPC bilayer (**Figure S8A**). However, increasing amounts of net tension appeared to lower ΔΣ in the imbalanced POPC bilayer (**Figure S8B**), suggesting that the two leaflet k_m_-s may be different. Indeed, estimates of the individual leaflet k_m_-s from the tension series showed that net tension softens the bilayer by predominantly softening the overpopulated bottom leaflet while the k_m_ of the underpopulated top leaflet remained unchanged (**Figure 7B**). Importantly, the k_m_ of the overpopulated leaflet decreased gradually, eventually reaching the k_m_ of the underpopulated leaflet. This provides a possible explanation for the plateauing of the bilayer torque density if the effect is dominated by ΔΣ (**Eq. 24**). And indeed, assuming constant position of the neutral plane, changes in ΔΣ alone can recapitulate the observed limited decrease of net bilayer torque (**Figure 7C**). These results suggest that differences between the elastic properties of the two leaflets of a number-asymmetric bilayer are major contributors to the effect of net tension on the bilayer propensity to curve.

## CONCLUSION

The ability of lipid bilayers to sustain asymmetries in the relative number of lipids between their leaflets provides a new dimension for altering the biophysical profile of a membrane. This can be exploited by both cellular machinery and engineered protocols to communicate signals in and out of membranous compartments and optimize their elasticity and interactions with targeted molecules. It is therefore important to understand how a bilayer responds to lipid number imbalance and what is the range of asymmetries it can tolerate while remaining intact.

Our work addresses these questions by using simple models to examine the interplay between asymmetry-induced internal bilayer stresses and externally applied net bilayer tension. Our findings illustrate that even though simulated and experimentally prepared bilayers may be subject to different structural and/or geometric constraints, once reconciled, these differences can reveal fundamental principles governing the behavior of the model systems. Our results indicate that bilayer tension can help stabilize number-asymmetric membranes but the effect can be drastically different depending on the direction of the tension and the stress in the leaflet whose deformation drives the instability. The response of a bilayer to number imbalance in hypotonic versus hypertonic conditions may therefore help reveal the relative stresses stored inside the leaflets and, as we have shown here, indicate whether stretching in the underfilled leaflet or compression in the overfilled leaflet dictate asymmetry-induced bilayer instabilities. From that point of view, while directly quantifying these stresses *in vitro* remains a formidable challenge, applying net tension presents a convenient tool for testing mechanistic hypotheses and increasing bilayer tolerance to lipid number imbalance in the absence of other known stress relievers like cholesterol.

For example, the ER harbors much lower levels of cholesterol (∼5 mol%) than the plasma membrane (∼40 mol%)^93^. In the latter, cholesterol is present at sufficient levels to oppose buckling of the overfilled leaflet under the phospholipid number imbalances that this membrane is thought to harbor in its resting state.^6^ In contrast, the lower cholesterol levels of the ER may be less capable of relaxing such asymmetry-induced bilayer instabilities, possibly enabling this organelle to support the differential tension and asymmetric buckles underlying lipid droplet emergence^23,24^. Still, even in the presence of lower cholesterol levels in the ER, these buckles may still be influenced by other forces, namely net bilayer tension, as our study has emphasized. In our simulations, we found that positive bilayer tension opposes asymmetry-induced buckling. These results thus suggest another possible route for how positive bilayer tension impedes proper asymmetric emergence of lipid droplets, as in prior observations^50^: that is, by increasing the energy barriers for buckles which initiate this process. The interplay between differential and net tension in membranes is likely to be important in other biophysically relevant contexts, warranting further studies.

## ACKNOWLEDGMENTS

We would like to thank Tobias Baumgart for helpful discussions and Ilya Levental for his support and valuable advice. This work was supported by the SciLifeLab & Wallenberg Data Driven Life Science Program (grant KAW 2024.0159) and the Swedish Research Council (grant 2025-04114) to M.D. as well as by the National Institutes of Health Institutes of General Medical Science and National Cancer Institute (grant R35GM13949-08 and 5R21CA300756-02) to T.R. Computational resources were provided by the National Academic Infrastructure for Supercomputing in Sweden (NAISS) funded by the Swedish Research Council, through the Dardel system under project 2026/3-9. We thank Dr. Tobias Baumgart who edited earlier iterations of the mechanical models in this study (and also previously suggested that the lipid loss/gain and geometric frustration models tabulate the same mechanical stresses in number-asymmetric bilayers).

## REFERENCES

1 Haynes, W. M., Lide, D. R. & Bruno, T. J. CRC handbook of chemistry and physics : a ready-reference book of chemical and physical data. 97th edition, 2016-2017 / Editor-in-Chief: W.M. Haynes. edn, (CRC Press, 2017).

2 Gorter, E. & Grendel, F. ON BIMOLECULAR LAYERS OF LIPOIDS ON THE CHROMOCYTES OF THE BLOOD. Journal of Experimental Medicine 41, 439–443 (1925). 10.1084/jem.41.4.439

3 Bretscher, M. S. PHOSPHATIDYL-ETHANOLAMINE - DIFFERENTIAL LABELING IN INTACT CELLS AND CELL GHOSTS OF HUMAN ERYTHROCYTES BY A MEMBRANE-IMPERMEABLE REAGENT. JOURNAL OF MOLECULAR BIOLOGY 71, 523-+ (1972). 10.1016/0022-2828(72)90028-4

4 Verkleij, A. J. et al. The asymmetric distribution of phospholipids in the human red cell membrane. A combined study using phospholipases and freeze-etch electron microscopy. Biochimica et Biophysica Acta (BBA) - Biomembranes 323, 178–193 (1973). 10.1016/0005-2736(73)90143-0

5 Seigneuret, M. & Devaux, P. F. ATP-DEPENDENT ASYMMETRIC DISTRIBUTION OF SPIN-LABELED PHOSPHOLIPIDS IN THE ERYTHROCYTE-MEMBRANE - RELATION TO SHAPE CHANGES. PROCEEDINGS OF THE NATIONAL ACADEMY OF SCIENCES OF THE UNITED STATES OF AMERICA-BIOLOGICAL SCIENCES 81, 3751–3755 (1984). 10.1073/pnas.81.12.3751

6 Doktorova, M. et al. Cell membranes sustain phospholipid imbalance via cholesterol asymmetry. CELL 188, 2586–2602 (2025). 10.1016/j.cell.2025.02.034

7 Lorent, J. H. et al. Plasma membranes are asymmetric in lipid unsaturation, packing and protein shape. NATURE CHEMICAL BIOLOGY 16, 644-+ (2020). 10.1038/s41589-020-0529-6

8 Sharpe, H. J., Stevens, T. J. & Munro, S. A Comprehensive Comparison of Transmembrane Domains Reveals Organelle-Specific Properties. CELL 142, 158–169 (2010). 10.1016/j.cell.2010.05.037

9 Doktorova, M., Symons, J. L. & Levental, I. Structural and functional consequences of reversible lipid asymmetry in living membranes. NATURE CHEMICAL BIOLOGY 16, 1321–1330 (2020). 10.1038/s41589-020-00688-0

10 Gurdap, C. O. et al. Cell surface remodeling caused by the loss of the flippase subunit TMEM30A in immune cells. Journal of Cell Science 139, jcs264813 (2026). 10.1242/jcs.264813

11 Sputay, D. et al. Immune cell activation produces locally scrambled foci of plasma membrane lipids. FARADAY DISCUSSIONS 259, 45–59 (2025). 10.1039/d4fd00205a

12 Hossein, A. & Deserno, M. Spontaneous Curvature, Differential Stress, and Bending Modulus of Asymmetric Lipid Membranes. BIOPHYSICAL JOURNAL 118, 624–642 (2020). 10.1016/j.bpj.2019.11.3398

13 Mui, B. L. S., Dobereiner, H. G., Madden, T. D. & Cullis, P. R. INFLUENCE OF TRANSBILAYER AREA ASYMMETRY ON THE MORPHOLOGY OF LARGE UNILAMELLAR VESICLES. BIOPHYSICAL JOURNAL 69, 930–941 (1995). 10.1016/S0006-3495(95)79967-2

14 Rahimi, M. et al. Shape Transformations of Lipid Bilayers Following Rapid Cholesterol Uptake. BIOPHYSICAL JOURNAL 111, 2651–2657 (2016). 10.1016/j.bpj.2016.11.016

15 Reagle, T., Xie, Y. X., Li, Z. Y., Carnero, W. & Baumgart, T. Methyl-β-cyclodextrin asymmetrically extracts phospholipid from bilayers, granting tunable control over differential stress in lipid vesicles. SOFT MATTER 20, 4291–4307 (2024). 10.1039/d3sm01772a

16 Varma, M. & Deserno, M. Distribution of cholesterol in asymmetric membranes driven by composition and differential stress. BIOPHYSICAL JOURNAL 121, 4001–4018 (2022). 10.1016/j.bpj.2022.07.032

17 Wesnak, N. & Deserno, M. Stochastic process description of lipid flip-flop. JOURNAL OF CHEMICAL PHYSICS 164 (2026). 10.1063/5.0326588

18 Collins, M. D. & Keller, S. L. Tuning lipid mixtures to induce or suppress domain formation across leaflets of unsupported asymmetric bilayers. PROCEEDINGS OF THE NATIONAL ACADEMY OF SCIENCES OF THE UNITED STATES OF AMERICA 105, 124–128 (2008). 10.1073/pnas.0702970105

19 Enoki, T. A. & Heberle, F. A. Experimentally determined leaflet-leaflet phase diagram of an asymmetric lipid bilayer. PROCEEDINGS OF THE NATIONAL ACADEMY OF SCIENCES OF THE UNITED STATES OF AMERICA 120 (2023). 10.1073/pnas.2308723120

20 Foley, S. L., Hossein, A. & Deserno, M. Fluid-gel coexistence in lipid membranes under differential stress. BIOPHYSICAL JOURNAL 121, 2997–3009 (2022). 10.1016/j.bpj.2022.07.021

21 Segrest, J. P. et al. Surface Density-Induced Pleating of a Lipid Monolayer Drives Nascent High-Density Lipoprotein Assembly. STRUCTURE 23, 1214–1226 (2015). 10.1016/j.str.2015.05.010

22 Sreekumari, A. & Lipowsky, R. Large stress asymmetries of lipid bilayers and nanovesicles generate lipid flip-flops and bilayer instabilities. SOFT MATTER 18, 6066–6078 (2022). 10.1039/d2sm00618a

23 Chorlay, A. et al. Membrane Asymmetry Imposes Directionality on Lipid Droplet Emergence from the ER. DEVELOPMENTAL CELL 50, 25-+ (2019). 10.1016/j.devcel.2019.05.003

24 Chorlay, A. & Thiam, A. R. An Asymmetry in Monolayer Tension Regulates Lipid Droplet Budding Direction. BIOPHYSICAL JOURNAL 114, 631–640 (2018). 10.1016/j.bpj.2017.12.014

25 Sakuragi, T. & Nagata, S. Regulation of phospholipid distribution in the lipid bilayer by flippases and scramblases. NATURE REVIEWS MOLECULAR CELL BIOLOGY 24, 576–596 (2023). 10.1038/s41580-023-00604-z

26 Mathiowetz, A. J. et al. CLCC1 promotes hepatic neutral lipid flux and nuclear pore complex assembly. NATURE (2026). 10.1038/s41586-025-10064-4

27 Wu, L. Z. et al. CLCC1 governs ER bilayer equilibration to maintain lipid homeostasis. NATURE (2026). 10.1038/s41586-026-10161-y

28 Huang, D. et al. TMEM41B acts as an ER scramblase required for lipoprotein biogenesis and lipid homeostasis. CELL METABOLISM 33, 1655-+ (2021). 10.1016/j.cmet.2021.05.006

29 Doktorova, M. et al. Cell membranes sustain phospholipid imbalance via cholesterol asymmetry. CELL 188 (2025). 10.1016/j.cell.2025.02.034

30 Lipowsky, R. Spontaneous tubulation of membranes and vesicles reveals membrane tension generated by spontaneous curvature. FARADAY DISCUSSIONS 161, 305–331 (2013). 10.1039/c2fd20105d

31 Lipowsky, R. Coupling of bending and stretching deformations in vesicle membranes. ADVANCES IN COLLOID AND INTERFACE SCIENCE 208, 14–24 (2014). 10.1016/j.cis.2014.02.008

32 Kinnun, J. J., Mallikarjunaiah, K. J., Petrache, H. I. & Brown, M. F. Elastic deformation and area per lipid of membranes: Atomistic view from solid-state deuterium NMR spectroscopy. BIOCHIMICA ET BIOPHYSICA ACTA-BIOMEMBRANES 1848, 246–259 (2015). 10.1016/j.bbamem.2014.06.004

33 Berthaud, A. et al. Spreading of porous vesicles subjected to osmotic shocks: the role of aquaporins. SOFT MATTER 12, 1601–1609 (2016). 10.1039/c5sm01654a

34 Liu, X. Y., Stenhammar, J., Wennerstrom, H. & Sparr, E. Vesicles Balance Osmotic Stress with Bending Energy That Can Be Released to Form Daughter Vesicles. JOURNAL OF PHYSICAL CHEMISTRY LETTERS 13, 498–507 (2022). 10.1021/acs.jpclett.1c03369

35 Shibly, S. U. A., Ghatak, C., Karal, M. A. S., Moniruzzaman, M. & Yamazaki, M. Experimental Estimation of Membrane Tension Induced by Osmotic Pressure. BIOPHYSICAL JOURNAL 111, 2190–2201 (2016). 10.1016/j.bpj.2016.09.043

36 Li, Y. H., Lipowsky, R. & Dimova, R. Membrane nanotubes induced by aqueous phase separation and stabilized by spontaneous curvature. PROCEEDINGS OF THE NATIONAL ACADEMY OF SCIENCES OF THE UNITED STATES OF AMERICA 108, 4731–4736 (2011). 10.1073/pnas.1015892108

37 Adams, P. G., Lamoureux, L., Swingle, K. L., Mukundan, H. & Montaño, G. A. Lipopolysaccharide-Induced Dynamic Lipid Membrane Reorganization: Tubules, Perforations, and Stacks. BIOPHYSICAL JOURNAL 106, 2395–2407 (2014). 10.1016/j.bpj.2014.04.016

38 Arouri, A., Kiessling, V., Tamm, L., Dathe, M. & Blume, A. Morphological Changes Induced by the Action of Antimicrobial Peptides on Supported Lipid Bilayers. JOURNAL OF PHYSICAL CHEMISTRY B 115, 158–167 (2011). 10.1021/jp107577k

39 Domanov, Y. A. & Kinnunen, P. K. J. Antimicrobial peptides temporins B and L induce formation of tubular lipid protrusions from supported phospholipid bilayers. BIOPHYSICAL JOURNAL 91, 4427–4439 (2006). 10.1529/biophysj.106.091702

40 Machán, R., Miszta, A., Hermens, W. & Hof, M. Real-time monitoring of melittin-induced pore and tubule formation from supported lipid bilayers and its physiological relevance. CHEMISTRY AND PHYSICS OF LIPIDS 163, 200–206 (2010). 10.1016/j.chemphyslip.2009.11.005

41 Chen, D. & Santore, M. M. Large effect of membrane tension on the fluid-solid phase transitions of two-component phosphatidylcholine vesicles. PROCEEDINGS OF THE NATIONAL ACADEMY OF SCIENCES OF THE UNITED STATES OF AMERICA 111, 179–184 (2014). 10.1073/pnas.1314993111

42 Portet, T., Gordon, S. E. & Keller, S. L. Increasing Membrane Tension Decreases Miscibility Temperatures; an Experimental Demonstration via Micropipette Aspiration. BIOPHYSICAL JOURNAL 103, L35–L37 (2012). 10.1016/j.bpj.2012.08.061

43 Uline, M. J., Schick, M. & Szleifer, I. Phase Behavior of Lipid Bilayers under Tension. BIOPHYSICAL JOURNAL 102, 517–522 (2012). 10.1016/j.bpj.2011.12.050

44 Evans, E. & Rawicz, W. ENTROPY-DRIVEN TENSION AND BENDING ELASTICITY IN CONDENSED-FLUID MEMBRANES. PHYSICAL REVIEW LETTERS 64, 2094–2097 (1990). 10.1103/PhysRevLett.64.2094

45 Bhatia, T., Agudo-Canalejo, J., Dimova, R. & Lipowsky, R. Membrane Nanotubes Increase the Robustness of Giant Vesicles. ACS NANO 12, 4478–4485 (2018). 10.1021/acsnano.8b00640

46 Shi, Z. & Baumgart, T. Membrane tension and peripheral protein density mediate membrane shape transitions. Nature Communications 6 (2015). 10.1038/ncomms6974

47 Evans, E., Heinrich, V., Ludwig, F. & Rawicz, W. Dynamic tension spectroscopy and strength of biomembranes. BIOPHYSICAL JOURNAL 85, 2342–2350 (2003). 10.1016/S0006-3495(03)74658-X

48 Karal, M. A., Levadnyy, V. & Yamazaki, M. Analysis of constant tension-induced rupture of lipid membranes using activation energy. PHYSICAL CHEMISTRY CHEMICAL PHYSICS 18, 13487–13495 (2016). 10.1039/c6cp01184e

49 Rawicz, W., Smith, B. A., McIntosh, T. J., Simon, S. A. & Evans, E. Elasticity, strength, and water permeability of bilayers that contain raft microdomain-forming lipids. BIOPHYSICAL JOURNAL 94, 4725–4736 (2008). 10.1529/biophysj.107.121731

50 Ben M’barek, K. et al. ER Membrane Phospholipids and Surface Tension Control Cellular Lipid Droplet Formation. DEVELOPMENTAL CELL 41, 591-+ (2017). 10.1016/j.devcel.2017.05.012

51 Reagle, T. R., Xie, Y., Li, Z., Carnero, W. & Baumgart, T. Methyl-β-Cyclodextrin Asymmetrically Extracts Phospholipid from Bilayers, Granting Tunable Control over Differential Stress in Lipid Vesicles. Soft Matter (2024). 10.1039/D3SM01772A

52 Steinkühler, J. et al. Superelasticity of Plasma- and Synthetic Membranes Resulting from Coupling of Membrane Asymmetry, Curvature, and Lipid Sorting. ADVANCED SCIENCE 8 (2021). 10.1002/advs.202102109

53 Farge, E. & Devaux, P. F. SHAPE CHANGES OF GIANT LIPOSOMES INDUCED BY AN ASYMMETRIC TRANSMEMBRANE DISTRIBUTION OF PHOSPHOLIPIDS. BIOPHYSICAL JOURNAL 61, 347–357 (1992). 10.1016/S0006-3495(92)81841-6

54 Boroske, E., Elwenspoek, M. & Helfrich, W. OSMOTIC SHRINKAGE OF GIANT EGG-LECITHIN VESICLES. BIOPHYSICAL JOURNAL 34, 95–109 (1981). 10.1016/S0006-3495(81)84839-4

55 Alam, J. M. & Yamazaki, M. Spontaneous insertion of lipopolysaccharide into lipid membranes from aqueous solution. CHEMISTRY AND PHYSICS OF LIPIDS 164, 166–174 (2011). 10.1016/j.chemphyslip.2010.12.008

56 Dasgupta, R., Miettinen, M. S., Fricke, N., Lipowsky, R. & Dimova, R. The glycolipid GM1 reshapes asymmetric biomembranes and giant vesicles by curvature generation. PROCEEDINGS OF THE NATIONAL ACADEMY OF SCIENCES OF THE UNITED STATES OF AMERICA 115, 5756–5761 (2018). 10.1073/pnas.1722320115

57 Shukla, S., Jin, R., Robustelli, J., Zimmerman, Z. E. & Baumgart, T. PIP2 Reshapes Membranes through Asymmetric Desorption. BIOPHYSICAL JOURNAL 117, 962–974 (2019). 10.1016/j.bpj.2019.07.047

58 Andres, P. D. et al. Flippase-Mediated Hybrid Vesicle Division. ADVANCED MATERIALS 37 (2025). 10.1002/adma.202504519

59 Ezanno, P., Cribier, S. & Devaux, P. F. Asymmetrical stress generated by the erythrocyte lipid flippase triggers multiple bud formation on the surface of spherical giant liposomes. EUROPEAN BIOPHYSICS JOURNAL WITH BIOPHYSICS LETTERS 39, 1277–1280 (2010). 10.1007/s00249-009-0557-3

60 Papadopulos, A. et al. Flippase activity detected with unlabeled lipids by shape changes of giant unilamellar vesicles. JOURNAL OF BIOLOGICAL CHEMISTRY 282, 15559–15568 (2007). 10.1074/jbc.M604740200

61 Bian, X., Zhang, Z., Xiong, Q. C., De Camilli, P. & Lin, C. X. A programmable DNA-origami platform for studying lipid transfer between bilayers. NATURE CHEMICAL BIOLOGY 15, 830-+ (2019). 10.1038/s41589-019-0325-3

62 Horenkamp, F. A., Valverde, D. P., Nunnari, J. & Reinisch, K. M. Molecular basis for sterol transport by StART-like lipid transfer domains. EMBO JOURNAL 37 (2018). 10.15252/embj.201798002

63 Maeda, S., Otomo, C. & Otomo, T. The autophagic membrane tether ATG2A transfers lipids between membranes. ELIFE 8 (2019). 10.7554/eLife.45777

64 Robinson, C. et al. Differential lipid selectivity of StARD phospholipid transporters revealed by native MS. Research Square (2026). 10.21203/rs.3.rs-8591680/v1

65 Titeca, K. et al. Systematic analyses of lipid mobilization by human lipid transfer proteins. NATURE (2026). 10.1038/s41586-025-10040-y

66 Brooks, B. R. et al. CHARMM: The Biomolecular Simulation Program. JOURNAL OF COMPUTATIONAL CHEMISTRY 30, 1545–1614 (2009). 10.1002/jcc.21287

67 Jo, S., Kim, T., Iyer, V. G. & Im, W. CHARMM-GUI: a web-based graphical user interface for CHARMM. J Comput Chem 29, 1859–1865 (2008). 10.1002/jcc.20945

68 Lee, J. et al. CHARMM-GUI Input Generator for NAMD, GROMACS, AMBER, OpenMM, and CHARMM/OpenMM Simulations Using the CHARMM36 Additive Force Field. JOURNAL OF CHEMICAL THEORY AND COMPUTATION 12, 405–413 (2016). 10.1021/acs.jctc.5b00935

69 Wu, E. L. et al. CHARMM-GUI Membrane Builder Toward Realistic Biological Membrane Simulations. JOURNAL OF COMPUTATIONAL CHEMISTRY 35, 1997–2004 (2014). 10.1002/jcc.23702

70 Souza, P. C. T. et al. Martini 3: a general purpose force field for coarse-grained molecular dynamics. NATURE METHODS 18, 382-+ (2021). 10.1038/s41592-021-01098-3

71 Pedersen, K. B. et al. The Martini 3 Lipidome: Expanded and Refined Parameters Improve Lipid Phase Behavior. ACS CENTRAL SCIENCE 11, 1598–1610 (2025). 10.1021/acscentsci.5c00755

72 Abraham, M. J. et al. GROMACS: High performance molecular simulations through multi-level parallelism from laptops to supercomputers. SoftwareX 1-2, 19–25 (2015). 10.1016/j.softx.2015.06.001

73 Phillips, J. C. et al. Scalable molecular dynamics on CPU and GPU architectures with NAMD. JOURNAL OF CHEMICAL PHYSICS 153 (2020). 10.1063/5.0014475

74 Chodera, J. D. A Simple Method for Automated Equilibration Detection in Molecular Simulations. JOURNAL OF CHEMICAL THEORY AND COMPUTATION 12, 1799–1805 (2016). 10.1021/acs.jctc.5b00784

75 Gullingsrud, J., Babakhani, A. & McCammon, J. A. Computational investigation of pressure profiles in lipid bilayers with embedded proteins. MOLECULAR SIMULATION 32, 831–838 (2006). 10.1080/08927020600779350

76 Doktorova, M. & Weinstein, H. Accurate In Silico Modeling of Asymmetric Bilayers Based on Biophysical Principles. BIOPHYSICAL JOURNAL 115, 1638–1643 (2018). 10.1016/j.bpj.2018.09.008

77 Foley, S. L. & Deserno, M. in BIOPHYSICAL APPROACHES FOR THE STUDY OF MEMBRANE STRUCTURE-PART B: Theory and Simulations Vol. 701 (eds M. Deserno & T. Baumgart) 83–122 (2024).

78 Feller, S. E. & Pastor, R. W. Constant surface tension simulations of lipid bilayers: The sensitivity of surface areas and compressibilities. JOURNAL OF CHEMICAL PHYSICS 111, 1281–1287 (1999). 10.1063/1.479313

79 Kunsch, H. R. THE JACKKNIFE AND THE BOOTSTRAP FOR GENERAL STATIONARY OBSERVATIONS. ANNALS OF STATISTICS 17, 1217–1241 (1989). 10.1214/aos/1176347265

80 Campelo, F., Arnarez, C., Marrink, S. J. & Kozlov, M. M. Helfrich model of membrane bending: From Gibbs theory of liquid interfaces to membranes as thick anisotropic elastic layers. ADVANCES IN COLLOID AND INTERFACE SCIENCE 208, 25–33 (2014). 10.1016/j.cis.2014.01.018

81 Foley, S. L., Varma, M., Hossein, A. & Deserno, M. Elastic and thermodynamic consequences of lipid membrane asymmetry. EMERGING TOPICS IN LIFE SCIENCES 7, 95–110 (2023). 10.1042/ETLS20220084

82 Scott, H. L. et al. On the Mechanism of Bilayer Separation by Extrusion, or Why Your LUVs Are Not Really Unilamellar. BIOPHYSICAL JOURNAL 117, 1381–1386 (2019). 10.1016/j.bpj.2019.09.006

83 Mallikarjunaiah, K. J. et al. Solid-State 2H NMR Shows Equivalence of Dehydration and Osmotic Pressures in Lipid Membrane Deformation. BIOPHYSICAL JOURNAL 100, 98–107 (2011). 10.1016/j.bpj.2010.11.010

84 Petrache, H. I., Dodd, S. W. & Brown, M. F. Area per lipid and acyl length distributions in fluid phosphatidylcholines determined by 2H NMR spectroscopy. BIOPHYSICAL JOURNAL 79, 3172–3192 (2000). 10.1016/S0006-3495(00)76551-9

85 Smaby, J. M., Kulkarni, V. S., Momsen, M. & Brown, R. E. The interfacial elastic packing interactions of galactosylceramides, sphingomyelins, and phosphatidylcholines. Biophysical Journal 70, 868–877 (1996). 10.1016/s0006-3495(96)79629-7

86 Smaby, J. M., Momsen, M. M., Brockman, H. L. & Brown, R. E. Phosphatidylcholine acyl unsaturation modulates the decrease in interfacial elasticity induced by cholesterol. Biophysical Journal 73, 1492–1505 (1997). 10.1016/s0006-3495(97)78181-5

87 Heberle, F. A. & Doktorova, M. Exploring the sensitivities of experimental techniques to various types of membrane asymmetry using atomistic simulations. FARADAY DISCUSSIONS 259 (2025). 10.1039/d4fd00200h

88 Rozycki, B. & Lipowsky, R. Spontaneous curvature of bilayer membranes from molecular simulations: Asymmetric lipid densities and asymmetric adsorption. JOURNAL OF CHEMICAL PHYSICS 142 (2015). 10.1063/1.4906149

89 Huang, Z. & London, E. Effect of Cyclodextrin and Membrane Lipid Structure upon Cyclodextrin-Lipid Interaction. LANGMUIR 29, 14631–14638 (2013). 10.1021/la4031427

90 Jahnig, F. LIPID EXCHANGE BETWEEN MEMBRANES. BIOPHYSICAL JOURNAL 46, 687–694 (1984).

91 Bennett, W. F. D. & Tieleman, D. P. The Importance of Membrane Defects-Lessons from Simulations. ACCOUNTS OF CHEMICAL RESEARCH 47, 2244–2251 (2014). 10.1021/ar4002729

92 Dymond, M. K. Lipid monolayer spontaneous curvatures: A collection of published values. CHEMISTRY AND PHYSICS OF LIPIDS 239 (2021). 10.1016/j.chemphyslip.2021.105117

93 van Meer, G. & de Kroon, A. Lipid map of the mammalian cell. JOURNAL OF CELL SCIENCE 124, 5–8 (2011). 10.1242/jcs.071233

