## Supporting Material for "Net tension increases bilayer tolerance for lipid number imbalance"


The supporting material consists of 4 sections, 6 tables and 8 figures.

### Section S1. Geometric frustration model

The mechanical stresses incurred from lipid flip-flop and asymmetric adjustment under the constraints of fixed bilayer area and flat morphology can be described by the area frustration in the leaflets arising from the corresponding lipid loss/gain as outlined in the main text. Alternatively, they can also be described by the geometric frustration incurred from the inability of the bilayer to relax these stresses by bending. Here, we account for the mechanical stresses associated with geometric frustration in the framework of the so-called generalized bilayer-couple model[1], as recently used in this context[2,3]. When a number-asymmetric bilayer is constrained to a planar geometry, the differential tension it harbors relative to its preferred, curved geometry is given by[4]:

**Eq. S1:**
$$\Delta\Sigma^{\mathrm{II}} = -\frac{\mathrm{k_{nl}}\overline{\mathrm{H}}_0}{\mathrm{z}_0} = -2\mathrm{k_m}\mathrm{z}_0\overline{\mathrm{H}}_0,$$

where $\mathrm{k_{nl}}$ is the <u>n</u>on<u>l</u>ocal bending modulus of the bilayer, $\overline{\mathrm{H}}_0$ is the nonlocal spontaneous (total) curvature determined by the value of $\eta$, and $\mathrm{z}_0$ is the distance separating the neutral surface of a leaflet from the midplane of the bilayer – assumed to be equivalent between the leaflets. $\mathrm{z}_0 \approx \mathrm{d}/2$, where $\mathrm{d}$ is the distance separating the leaflet-specific neutral surfaces.[5, 6] The second expression makes use of the fact that $\mathrm{k_{nl}} = 2\mathrm{k_m}\mathrm{z}_0^2$ for a 1-component bilayer.[5]

Because $\Delta\Sigma^{\mathrm{II}} = \sigma_{\mathrm{top}}^{\mathrm{II}} - \sigma_{\mathrm{bottom}}^{\mathrm{II}}$ and $\Sigma_{\mathrm{net}}^{\mathrm{II}} = \sigma_{\mathrm{top}}^{\mathrm{II}} + \sigma_{\mathrm{bottom}}^{\mathrm{II}}$, it follows that:

**Eq. S2:**
$$\Delta\Sigma^{\mathrm{II}} = \sigma_{\mathrm{top}}^{\mathrm{II}} - \left(\Sigma_{\mathrm{net}}^{\mathrm{II}} - \sigma_{\mathrm{top}}^{\mathrm{II}}\right) = 2\sigma_{\mathrm{top}}^{\mathrm{II}} - \Sigma_{\mathrm{net}}^{\mathrm{II}},$$

providing the leaflet-specific tensions as:

**Eq. S3:**
$$\sigma_{\mathrm{top}}^{\mathrm{II}} = \frac{\Delta\Sigma^{\mathrm{II}} + \Sigma_{\mathrm{net}}^{\mathrm{II}}}{2} = -\frac{2\mathrm{k_m}\mathrm{z}_0\overline{\mathrm{H}}_0 - \Sigma_{\mathrm{net}}^{\mathrm{II}}}{2}$$

and

**Eq. S4:**
$$\sigma_{\mathrm{bottom}}^{\mathrm{II}} = \frac{\Sigma_{\mathrm{net}}^{\mathrm{II}} - \Delta\Sigma^{\mathrm{II}}}{2} = \frac{2\mathrm{k_m}\mathrm{z}_0\overline{\mathrm{H}}_0 + \Sigma_{\mathrm{net}}^{\mathrm{II}}}{2}.$$

To use **Eqs. S3** and **S4** to tabulate $\sigma_{\mathrm{top}}^{\mathrm{II}}$ and $\sigma_{\mathrm{bottom}}^{\mathrm{II}}$ with respect to $\eta$ requires an expression for $\overline{\mathrm{H}}_0$ in terms of this parameter. $\overline{\mathrm{H}}_0$ is defined as:[1]

**Eq. S5:**
$$\overline{\mathrm{H}}_0 = \frac{\Delta\mathrm{A}_0}{\mathrm{d}\mathrm{A_{bi}}} = \frac{\Delta\mathrm{A}_0}{2\mathrm{z}_0\mathrm{A_{bi}}},$$

where $\mathrm{A_{bi}}$ is the surface area of the bilayer and $\Delta\mathrm{A}_0$ is the difference between the surface areas of the top and bottom leaflets if lipids in these leaflets were allowed to adopt $\mathrm{a}_0$ (i.e., corresponding to a complete lifting of all surface area constraints imposed upon leaflets by apposition in a bilayer). The second expression made use of $\mathrm{z}_0 \approx \mathrm{d}/2$. $\Delta\mathrm{A}_0$ is given by:[7]

**Eq. S6:**
$$\Delta\mathrm{A}_0 = \mathrm{a}_0\left(\mathrm{N_{top}} - \mathrm{N_{bottom}}\right)$$

$$= \mathrm{a}_0\mathrm{N_{bottom}}(\eta - 1).$$

Then, $A_{bi}$ is expressed in terms of how many lipids are initially present in the symmetric, planar bilayer via:

**Eq. S7:** $A_{bi} = \frac{a_0 N_{total}^{i}}{2}$.

Therefore, substituting **Eqs. S6** and **S7** into **Eq. S5**, $\overline{H}_0$ is given by:

**Eq. S8:** $\overline{H}_0 = \left(\frac{N_{bottom}}{N_{total}^{i}}\right)\frac{(\eta-1)}{z_0}$.

For equivalent $\eta$, the ratio $N_{bottom}/N_{total}^{i}$ takes on different values depending upon whether $\eta$ is adjusted via flipping or asymmetric adjustment. So, variation of $\overline{H}_0$ with respect to $\eta$ depends on the pathway, conveying path-dependence to $\Delta\Sigma^{II}$, $\sigma_{top}^{II}$, and $\sigma_{bottom}^{II}$. Below, we derive pathway-specific expressions for $\overline{H}_0$ and mechanical stresses in terms of $\eta$.

*Flipping pathway in the geometric frustration model.* For flipping, the total number of lipids in the bilayer remains unchanged as $\eta$ is adjusted. Therefore, $N_{total} = N_{total}^{i}$ and the ratio $N_{bottom}/N_{total}^{i}$ is equivalent to the mole fraction of lipids in the bottom leaflet, i.e., $\chi_{bottom}$. Since $\chi_{bottom} = 1/(1+\eta)$ (**Eq. 4**), the expression for $\overline{H}_0$ (**Eq. S8**) becomes:

**Eq. S9:** $\overline{H}_0 = \frac{(\eta-1)}{z_0(1+\eta)}$.

Then, since flipping proceeds under $\Sigma_{net}^{II} \approx 0$, using the above expression for $\overline{H}_0$ with prior expressions for $\sigma_{top}^{II}$ and $\sigma_{bottom}^{II}$ (**Eqs. S3** and **S4**) yields:

**Eq. S10:** $\sigma_{top}^{II} = -\frac{2k_m z_0 \overline{H}_0}{2} = -k_m\frac{(\eta-1)}{(1+\eta)}$

**Eq. S11:** $\sigma_{bottom}^{II} = \frac{2k_m z_0 \overline{H}_0}{2} = k_m\frac{(\eta-1)}{(1+\eta)}$,

with $\Delta\Sigma^{II}$ given by:

**Eq. S12:** $\Delta\Sigma^{II} = -2k_m\frac{(\eta-1)}{(1+\eta)}$.

Comparing **Eqs. S10** and **S11** to **Eqs. 8** and **9** in the main text, we find that they are the same to first order for $\eta$ around 1, showing that for small imbalances the stresses from geometric frustration are very similar to those from lipid loss/gain.

*Asymmetric adjustment pathway in the geometric frustration model.* For asymmetric adjustment, since the bottom leaflet remains untouched for all number imbalances, $N_{bottom} = N_{bottom}^{i}$ and $N_{total}^{i} = 2N_{bottom}^{i}$, permitting the following expression for $\overline{H}_0$ (**Eq. S8**):

**Eq. S13:** $\overline{H}_0 = \frac{(\eta-1)}{2z_0}$

Then, since asymmetric adjustment proceeds under $\sigma_{\text{bottom}}^{\text{II}} = 0$, it follows that non-zero $\sigma_{\text{top}}^{\text{II}}$ incurred by lipid loss/gain in the upper leaflet is fully unbalanced, resulting in $\Sigma_{\text{net}}^{\text{II}} = \sigma_{\text{top}}^{\text{II}}$. Substituting $\Sigma_{\text{net}}^{\text{II}} = \sigma_{\text{top}}^{\text{II}}$ into $\Delta\Sigma^{\text{II}} = 2\sigma_{\text{top}}^{\text{II}} - \Sigma_{\text{net}}^{\text{II}}$ (**Eq. S2**) and rearranging shows that:

**Eq. S14:** $$\sigma_{\text{top}}^{\text{II}} = \Delta\Sigma^{\text{II}} = -2\mathrm{k_m z_0 \overline{H}_0} = \mathrm{k_m}(1 - \eta)$$

**Eq. S15:** $$\sigma_{\text{bottom}}^{\text{II}} = 0.$$

A series expansion of the expression for $\sigma_{\text{top}}^{\text{I}}$ from lipid loss/gain (**Eq. 14**) shows again that it is equivalent to **Eq. S14** to first order. Thus, in the limit of small imbalances, lipid loss/gain and geometric frustration present alternative routes for tabulating the same stresses (**Figure S1**).

#### Section S2. Calculating area per lipid from dehydration NMR data

We calculate the area per lipid from the NMR data of dehydrated DMPC bilayers at 45 degrees Celsius[8] as outlined in ref[9]. Briefly, the orientational order of lipid chain segment i relative to the local bilayer normal is described by a mean-field potential $\mathrm{U}(\beta)$ where $\beta$ is the angle between the C–D bond and the lipid director n. Defining $x = cos(\beta)$, $\epsilon_1 = -\frac{U_1}{k_B T}$, $\epsilon_2 = -\frac{3U_1}{2k_B T}$, where $\mathrm{U_1}$ and $\mathrm{U_2}$ are the coefficients for the first and second order Legendre polynomials when expanding $\mathrm{U}(\beta)$ in Legendre polynomials, the singlet orientational distribution function $f(\mathrm{x})$ can be expressed as $f(x) = \frac{1}{Z} exp(\epsilon_1 x + \epsilon_2 x^2)$. From this, with the approximation $\coth(\epsilon_1) \approx 1$, one gets:

**Eq. S16:** $$< x^{(i)} > = 1 - \frac{1}{\epsilon_1^{(i)}}, \epsilon_1^{(i)} = \frac{2}{1 - \sqrt{\frac{-8S_{CD}^{(i)} - 1}{3}}}$$

**Eq. S17:** $$< x^2 > = \frac{1 - 4S_{CD}}{3}$$

Using the plateau value $\mathrm{S_{CD}} = 0.277$ tabulated in the text from Figure 4 in ref[8], we get $<\mathrm{x}> = 0.8184$ and $<\mathrm{x}^2> = 0.7027$. The average area per lipid can be expressed as $<\mathrm{A}> = \mathrm{qA_m}$, where $q = < \frac{1}{x} > \approx 3 - 3 < x > + < x^2 > = 1.2146$ and $A_m = \frac{4V_{CH_2}}{D_M}$ where $V_{CH_2}$ is the volume of a methylene group and $\mathrm{D_m} = 2.54$ Å is the maximum length of a segment along the bilayer normal. The methylene group volume can be empirically approximated as a function of temperature as $V_{CH_2} \approx V_{CH_2}^0 + \alpha_{CH_2}(T - 273.15K)$ which with $V_{CH_2}^0 = 26.5\ \text{Å}^3$ and $\alpha_{CH_2} = 0.0325 \frac{\text{Å}^3}{K}$ gives $V_{CH_2} \approx 27.9625\ \text{Å}^3$. This gives $\mathrm{A_M} = 44.04\ \text{Å}^2$, which finally gives the estimated area per lipid as $<\mathrm{A}> = \mathrm{qA_m} \approx 53.5\ \text{Å}^2$.

#### Section S3. Estimating the lipid chemical activity, area-per-lipid, and tensions in the outer leaflets of vesicles at the breakpoint of a titration with MbCD

The chemical equilibrium between MbCD and lipid vesicles, involving the formation of MbCD-lipid complexes,[10] can be described by an equilibrium constant, denoted by $\mathrm{K_{total}}$, given by:[11, 12]

**Eq. S18:** $$\mathrm{K_{total}} = \frac{[\phi]}{\Lambda_{\text{out}}([\text{MbCD}]_{\text{total}} - 4[\phi])^4}$$

where $[\phi]$ is the equilibrium concentration of complexed lipid, $[\text{MbCD}]_{\text{total}}$ is the total concentration of MbCD, and $\Lambda_{\text{out}}$ is the equilibrium chemical activity in the outer leaflets of vesicles at the breakpoint.

The breakpoint of a titration falls at the intersection between a region of MbCD-lipid phase space where vesicles persist (depleted of some of their lipids) and a region where no vesicles persist. Accordingly, the breakpoint identifies a phase transition in MbCD-lipid phase space. At the breakpoint of a titration, all lipids in a mixture are either held in MbCD-lipid complexes or present as free monomeric lipids in solution. At the breakpoint and beyond, the concentration of free monomeric lipids falls below their critical bilayer concentrations, characterized by sub-nanomolar concentrations for diacyl phospholipids.[13] Because the critical bilayer concentration of such lipids is negligibly small compared to the micromolar and millimolar concentrations of lipids typically used in titrations with MbCD, the concentration of complexed lipid at the breakpoint and beyond is reasonably approximated as the total lipid added to a mixture, that is $[\text{lipid}]_{\text{total}}$.

With this approximation, **Eq. S18**, specified to the breakpoint of a titration, becomes:

**Eq. S19:**
$$K_{\text{total}} = \frac{[\text{lipid}]_{\text{total}}}{\Lambda_{\text{out}}^{\text{end}}\left([\text{MbCD}]_{\text{total}}^{\text{end}} - 4[\text{lipid}]_{\text{total}}\right)^4}$$

where $[\text{MbCD}]_{\text{out}}^{\text{end}}$ and $\Lambda_{\text{out}}^{\text{end}}$ are the total concentration of MbCD and chemical activity of lipid in the outer leaflets of vesicles at a titration breakpoint, repsectively.

Rearrangement of **Eq. S19** allows $\Lambda_{\text{out}}^{\text{end}}$ to be estimated in terms of experimentally-accessible parameters via:

**Eq. S20:**
$$\Lambda_{\text{out}}^{\text{end}} = \frac{[\text{lipid}]_{\text{total}}}{K_{\text{total}}\left([\text{MbCD}]_{\text{total}}^{\text{end}} - 4[\text{lipid}]_{\text{total}}\right)^4}$$

From a titration, $[\text{lipid}]_{\text{total}}$ and $[\text{MbCD}]_{\text{total}}^{\text{end}}$ are known and can be used with a literature estimate[12] of $K_{\text{total}} = 1200\ \text{M}^{-3}$ at 23 $^\circ$C to estimate corresponding $\Lambda_{\text{out}}^{\text{end}}$ using **Eq. S20**.

The parameter $\Lambda_{\text{out}}^{\text{end}}$ characterizes the point of MbCD-induced collapse, influenced by the areal strain experienced by lipids in vesicle outer leaflets. $\Lambda_{\text{out}}^{\text{end}}$ describes the “availability” of lipids to diffuse from the bilayer, engage in binding interactions, or undergo chemical reactions relative to some reference state. If this reference state is assigned as that experienced by lipids in a tensionless leaflet, in which they occupy their preferred area-per-lipid, denoted by $a_0$, then $\Lambda_{\text{out}}^{\text{end}}$ is given by:

**Eq. S21:**
$$\Lambda_{\text{out}}^{\text{end}} = \exp\left[\frac{\gamma\left[a_0^2 - \left(a_{\text{out}}^{\text{end}}\right)^2\right]}{k_B T a_0}\right]$$

where $\gamma$ is the interfacial free energy density of the leaflet-water interface, $a_{\text{out}}^{\text{end}}$ is the area-per-lipid in vesicle outer leaflets at the breakpoint, $k_B$ is the Boltzmann constant, and $T$ is temperature. **Eq. S20** is from a prior study[12] (Eq. 7 therein). **Eq. S21** communicates that the tendency of lipids to leave a leaflet is reduced as lipids therein experience more areal strain. **Eq. S21** can be rearranged to provide $a_{\text{out}}^{\text{end}}$ in terms of $\Lambda_{\text{out}}^{\text{end}}$ and various constants, yielding:

**Eq. S22:**
$$a_{\text{out}}^{\text{end}} = \sqrt{a_0\left(a_0 - \frac{k_B T}{\gamma}\ln \Lambda_{\text{out}}^{\text{end}}\right)}$$

Using an estimate of $\Lambda_{\text{out}}^{\text{end}}$ sourced from **Eq. S20**, a corresponding value of $a_{\text{out}}^{\text{end}}$ can be estimated using **Eq. S22**. Calculation of $\Lambda_{\text{out}}^{\text{end}}$ and $a_{\text{out}}^{\text{end}}$ are performed using $\gamma \approx 50\ \text{mN/m}$ and $a_0 \approx 0.63\ \text{nm}^2$ for POPC at 22 $^\circ$C[14, 15] and the results are listed in **Table S4**.

#### Section S4. Similarity of differential tensions in fixed area and NPT simulations, and correspondence with flip-flop model

The fixed area simulations that we performed were fixed at the mean area of the equilibrated NPT simulation of the symmetric system. This thus corresponds to the asymmetric extraction model where the bottom leaflet area per lipid is unchanged as the top leaflet area per lipid decreases with extraction, with corresponding predicted leaflet tensions in **Eqs. 14–15**. In the NPT simulations, the whole simulation box is allowed to fluctuate meaning that the bottom leaflet area per lipid is also allowed to change. Let the change in bottom leaflet area be denoted as $\Delta a_{bot,NPT} = \epsilon a_0$ for some $\epsilon$. Since both total leaflet areas are the same, this requires a corresponding change in the top leaflet area of $\frac{\epsilon a_0}{\eta}$, hence giving a total change with asymmetric extraction of $\Delta a_{top,NPT} = a_0(\frac{1-\eta}{\eta}) + \frac{\epsilon a_0}{\eta}$ where the first term is from **Eq. 12**. This gives the differential tension $\Delta\Sigma_{NPT}$:

**Eq. S23:**
$$\Delta\Sigma_{NPT} = \sigma_{top,NPT} - \sigma_{bot,NPT} = k_m \frac{(\Delta a_{top,NPT} - \Delta a_{bot,NPT})}{a_0} = k_m \frac{1-\eta}{\eta}(1+\epsilon)$$

which is just the predicted differential tension assuming fixed bottom area but with an added factor of $\frac{K_A}{2}\frac{1-\eta}{\eta}\epsilon$. In the NPT simulation, the barostat enforces a net tension of 0, and we can hence solve for $\epsilon$ as:

**Eq. S24:**
$$\sigma_{top,NPT} + \sigma_{bot,NPT} = k_m\left[\frac{1-\eta}{\eta} + \frac{\epsilon}{\eta}\right] + k_m\epsilon = 0 \rightarrow \epsilon = \frac{\eta-1}{\eta+1}$$

In our most asymmetric cases $0.9 \leq \eta \leq 1.0$ and inserting into **Eq. S24** gives $-0.053 \leq \epsilon \leq 0$. Considering that the difference in differential tension between the NPT and fixed area simulations is the term $\frac{K_A}{2}\frac{1-\eta}{\eta}\epsilon$, this means the difference is at most 0.7 mN/m which is less than our measurement errors on the of order 1.5 mN/m.

We can also compare how **Eq. S23** relates to the differential tension in the flip-flop model (**Eq. 11**). Since $\epsilon = \frac{\eta-1}{\eta+1}$ we have that $1 + \epsilon = \frac{2\eta}{\eta+1}$. Inserting this into **Eq. S23** gives:

**Eq. S25:**
$$\Delta\Sigma_{NPT} = k_m \frac{1-\eta}{\eta}\frac{2\eta}{\eta+1} = -2k_m\epsilon$$

By inverting the relation $\epsilon = \frac{\eta-1}{\eta+1}$ we have $\eta = \frac{1+\epsilon}{1-\epsilon}$, which inserted into Eq. 11 gives:

**Eq. S26:**
$$\Delta\Sigma^I = k_m \frac{1-(\frac{1+\epsilon}{1-\epsilon})^2}{2\frac{1+\epsilon}{1-\epsilon}} = -\frac{2k_m\epsilon}{1-\epsilon^2}$$

We thus have that $\Delta\Sigma^I = \frac{\Delta\Sigma_{NPT}}{1-\epsilon^2}$. For the asymmetric cases, when $|\epsilon| < 1$, we then have agreement between $\Delta\Sigma^I$ and $\Delta\Sigma_{NPT}$ to first order: $\Delta\Sigma^I = \frac{\Delta\Sigma_{NPT}}{1-\epsilon^2} \approx \Delta\Sigma_{NPT} + \epsilon^2\Delta\Sigma_{NPT} + \ldots$ . For our most asymmetric system, $\eta = 0.9$, $\epsilon = -0.053$ and so $\Delta\Sigma^I \approx 1.0027\Delta\Sigma_{NPT}$. The maximum difference is therefore less than 0.3%.

**Table S1:** Total simulation time, time analyzed and area per lipid (APL) of the top and bottom leaflet for all coarse-grained (CG) and all-atom (AA) simulations run without applied tension. The final row is the system run with fixed area and hence the APL is constant for all frames. X indicates that the bilayer buckles, with the time in parentheses being the time it happens. The reported values for APL are the mean APL with standard error from blocking in parentheses. Superscripts G and N indicate if the simulations were run with Gromacs or NAMD, respectively.

| model | Lipid | # Lipids top | Sim time / µs | | APL / $Å^2$ | |
|---|---|---|---|---|---|---|
| | | | Total | Analyzed | Top (error) | Bot (error) |
| CG | $POPC^G$ | 100 | 5 | 5 | 64.7 (0.03) | 64.7 (0.03) |
| | | 90 | 5 | 4.94 | 68.8 (0.01) | 61.9 (0.01) |
| | | 80 | 5 | 5 | 74.8 (0.01) | 59.9 (0.01) |
| | | 70 | 5 | 4.96 | 83.5 (0.01) | 58.5 (0.01) |
| | | 58 | 15 | 14.1 | 98.9 (0.02) | 57.3 (0.01) |
| | | 55 | 5 | X (4 µs) | | |
| | | 50 | 12.5 | X (0.2 µs) | | |
| | $DOPC^G$ | 100 | 10 | 10 | 67.5 (0.01) | 67.5 (0.01) |
| | | 70 | 10 | 10 | 86.9 (0.02) | 60.8 (0.01) |
| | | 65 | 10 | 10 | 95.5 (0.02) | 60.1 (0.01) |
| | | 64 | 10 | 10 | 93.7 (0.02) | 60.0 (0.01) |
| | | 63 | 10 | X (3.8 µs) | | |
| | | 60 | 10 | X (0.2 µs) | | |
| | $DMPC^G$ | 100 | 10 | 10 | 59.9 (0.01) | 59.9 (0.01) |
| | | 70 | 10 | 10 | 78.3 (0.01) | 54.8 (0.01) |
| | | 60 | 10 | 9.95 | 90.2 (0.01) | 54.1 (0.01) |
| | | 55 | 10 | 10 | 96.2 (0.02) | 52.9 (0.01) |
| | | 53 | 10 | X (9.8 µs) | | |
| | | 50 | 10 | X (instantly) | | |
| AA | $POPC^G$ | 100 | 1.8 | 1.8 | 64.0 (0.07) | 64.0 (0.07) |
| | | 98 | 1.8 | 1.7 | 64.6 (0.09) | 63.3 (0.09) |
| | | 96 | 2 | 1.9 | 65.2 (0.07) | 62.6 (0.07) |
| | | 94 | 2 | 1.9 | 66.1 (0.08) | 62.1 (0.07) |
| | | 92 | 2 | 2 | 66.9 (0.07) | 61.5 (0.07) |
| | | 90 | 2 | 2 | 67.7 (0.08) | 61.0 (0.07) |
| | $POPC^N$ | 100 | 1 | 1 | 64.5 (0.06) | 64.5 (0.06) |
| | | 98 | 1 | 0.6 | 65.1 (0.06) | 63.8 (0.06) |
| | | 95 | 1 | 1 | 66.2 (0.07) | 62.9 (0.07) |
| | | 93 | 1 | 1 | 67.0 (0.08) | 62.3 (0.07) |
| | | 90 | 1 | 1 | 68.3 (0.08) | 61.4 (0.07) |
| | $DOPC^G$ | 100 | 1 | 1 | 67.7 (0.06) | 67.7 (0.06) |
| | $DOPC^N$ | 100 | 0.45 | 0.45 | 68.2 (0.08) | 68.2 (0.08) |
| | | 98 | 0.5 | 0.48 | 68.8 (0.06) | 67.4 (0.06) |
| | | 96 | 0.5 | 0.46 | 69.6 (0.1) | 66.8 (0.09) |
| | | 94 | 0.45 | 0.45 | 70.4 (0.13) | 66.2 (0.12) |
| | | 92 | 0.5 | 0.48 | 71.3 (0.07) | 65.6 (0.07) |
| | | 90 | 0.45 | 0.43 | 72.2 (0.12) | 65.0 (0.1) |
| | $POPE^G$ | 100 | 2 | 1.9 | 56.6 (0.07) | 56.6 (0.07) |
| | | 98 | 2 | 2 | 57.2 (0.02) | 56.1 (0.07) |
| | | 96 | 2 | 2 | 57.7 (0.06) | 55.4 (0.06) |
| | | 94 | 2 | 2 | 58.4 (0.08) | 54.9 (0.08) |
| | | 92 | 2 | 1.9 | 59.2 (0.08) | 54.4 (0.08) |
| | | 90 | 2 | 2 | 60.2 (0.07) | 54.1 (0.07) |
| | $POPC^G$ fixed | 100 | 1 | 0.75 | 64.0 | 64.0 |
| | | 90 | 1 | 0.75 | 71.1 | 64.0 |

**Table S2:** Total simulation time, time analyzed and area per lipid (APL) of the top and bottom leaflet for all coarse-grained (CG) and all-atom (AA) simulations run with applied tension. Note that the DMPC systems all start with 50 lipids in the top leaflet, but the applied tension results in flip-flop so the indicated number of lipids is the number after flip-flop. X indicates that the bilayer buckles, with the time in parentheses being the time it happens. The reported values for APL are the mean APL with standard error from blocking in parentheses.

| model | Lipid | # Lipids top | Applied tension mN/m | Sim time / μs | | APL / $Å^2$ | |
|---|---|---|---|---|---|---|---|
| | | | | **Total** | **Analyzed** | **Top (error)** | **Bot (error)** |
| CG | POPC | 55 | 4 | 10 | 9.98 | 105.5 (0.03) | 58 (0.01) |
| | | 50 | 10 | 12.5 | 12.4 | 118.2 (0.03) | 59.1 (0.01) |
| | | 50 | 6 | 12.5 | 12.45 | 116.2 (0.03) | 58.1 (0.01) |
| | | 50 | 4 | 12.5 | X (0.08 μs) | | |
| | DOPC | 63 | 8 | 10 | 9.97 | 96.6 (0.02) | 60.9 (0.01) |
| | | 60 | 12 | 10 | 10 | 101.8 (0.03) | 61.1 (0.02) |
| | | 60 | 8 | 10 | 10 | 100.9 (0.03) | 60.5 (0.02) |
| | DMPC | 47 | 10 | 10 | 10 | 138.3 (0.01) | 63.1 (0.01 |
| | | 46 | 4 | 10 | 9.3 | 138.7 (0.02) | 61.3 (0.02) |
| | | 47 | 1 | 10 | 10 | 134.1 (0.02) | 61.2 (0.01) |
| | | 47 | 0.5 | 10 | 10 | 134 (0.02) | 61.1 (0.01) |
| AA | POPC Gromacs | 100 | 30 | 1.8 | 1.8 | 75.0 (0.11) | 75.0 (0.11) |
| | | 100 | 24 | 1.6 | 1.6 | 72.1 (0.08) | 72.1 (0.08) |
| | | 100 | 18 | 1.6 | 1.6 | 69.8 (0.11) | 69.8 (0.11) |
| | | 100 | 15 | 1.05 | 1.05 | 68.5 (0.13) | 68.5 (0.13) |
| | | 100 | 12 | 1.6 | 1.6 | 67.6 (0.08) | 67.6 (0.08) |
| | | 100 | 9 | 1.05 | 1.047 | 66.5 (0.10) | 66.5 (0.10) |
| | | 100 | 6 | 1.6 | 1.15 | 65.5 (0.08) | 65.5 (0.08) |
| | | 100 | 3 | 1.05 | 1.05 | 64.7 (0.10) | 64.7 (0.10) |
| | | 100 | -2 | 1 | 1 | 63.4 (0.09) | 63.4 (0.09) |
| | | 100 | -6 | 1 | 1 | 62.3 (0.08) | 62.3 (0.08) |
| | | 100 | -10 | 1 | 1 | 61.5 (0.08) | 61.5 (0.08) |
| | | 90 | 30 | 1 | 1 | 79.1 (0.17) | 71.2 (0.15) |
| | | 90 | 24 | 1 | 0.995 | 76.6 (0.11) | 68.9 (0.10) |
| | | 90 | 18 | 1 | 0.955 | 74.1 (0.12) | 66.7 (0.11) |
| | | 90 | 15 | 1 | 1 | 72.7 (0.12) | 65.4 (0.11) |
| | | 90 | 12 | 1 | 0.99 | 71.8 (0.11) | 64.6 (0.1) |
| | | 90 | 9 | 1 | 1 | 70.4 (0.10) | 63.3 (0.09) |
| | | 90 | 6 | 1 | 0.998 | 69.6 (0.12) | 62.6 (0.11) |
| | | 90 | 3 | 1 | 0.997 | 68.7 (0.13) | 61.8 (0.11) |
| | | 90 | -2 | 1 | 1 | 66.8 (0.13) | 60.2 (0.12) |
| | | 90 | -6 | 1 | 1 | 66.2 (0.11) | 59.5 (0.09) |
| | | 90 | -10 | 1 | 0.920 | 64.9 (0.10) | 58.4 (0.09) |

**Table S3:** Leaflet and bilayer torque density, and leaflet tensions for all-atom systems with and without applied net tension. The values reported are the means and standard error from blocking.

| Lipid | # Lipids top | Applied net tension mN/m | Torque density / kcal/mol/Å | | | Leaflet tension / mN/m | |
|---|---|---|---|---|---|---|---|
| | | | **Top (error)** | **Bot (error)** | **Net (error)** | **Top (error)** | **Bot (error)** |
| POPC Gromacs | 100 | 0 | 0.02 (0.02) | -0.02 (0.02) | 0 (0.04) | 0 (0.7) | 0 (0.7) |
| | 98 | 0 | 0.04 (0.02) | 0.03 (0.02) | 0.08 (0.04) | 1.8 (0.8) | -1.8 (0.8) |
| | 96 | 0 | 0.03 (0.02) | 0.0 (0.02) | 0.03 (0.04) | 2.1 (0.7) | -2.1 (0.7) |
| | 94 | 0 | 0.07 (0.02) | 0.07 (0.02) | 0.13 (0.04) | 4.0 (0.7) | -4.0 (0.7) |
| | 92 | 0 | 0.13 (0.02) | 0.15 (0.02) | 0.28 (0.04) | 6.3 (0.8) | -6.3 (0.8) |
| | 90 | 0 | 0.14 (0.02) | 0.16 (0.03) | 0.29 (0.04) | 7.1 (0.8) | -7.1 (0.8) |
| | 100 | 3 | 0.04 (0.02) | -0.02 (0.02) | 0.03 (0.04) | 1.3 (0.7) | 1.7 (0.7) |
| | 100 | 6 | 0.07 (0.02) | -0.03 (0.02) | 0.04 (0.04) | 2.9 (0.8) | 3.1 (0.8) |
| | 100 | 9 | 0.08 (0.02) | -0.09 (0.02) | -0.01 (0.04) | 3.3 (0.8) | 5.7 (0.8) |
| | 100 | 12 | 0.13 (0.02) | -0.11 (0.02) | 0.01 (0.03) | 6.4 (0.6) | 5.6 (0.6) |
| | 100 | 15 | 0.15 (0.02) | -0.15 (0.02) | 0.00 (0.04) | 7.4 (0.7) | 7.6 (0.7) |
| | 100 | 18 | 0.16 (0.02) | -0.17 (0.02) | -0.01 (0.03) | 9.0 (0.6) | 9.0 (0.6) |
| | 100 | 24 | 0.23 (0.01) | -0.21 (0.02) | 0.01(0.03) | 11.9 (0.6) | 12.1 (0.6) |
| | 100 | 30 | 0.27 (0.01) | -0.26 (0.01) | 0.02 (0.02) | 15.1 (0.5) | 14.8 (0.5) |
| | 100 | -2 | 0.04 (0.02) | -0.01 (0.02) | 0.03 (0.04) | -2.0 (0.74) | -0.0 (0.74) |
| | 100 | -6 | 0.06 (0.02) | -0.06 (0.02) | 0.00 (0.04) | -4.1 (0.74) | -1.9 (0.74) |
| | 100 | -10 | 0.11 (0.03) | -0.11 (0.03) | 0.00 (0.05) | -5.4 (0.84) | -4.7 (0.84) |
| | 90 | 3 | 0.17 (0.02) | 0.12 (0.02) | 0.30 (0.04) | 9.1 (0.8) | -6.1 (0.8) |
| | 90 | 6 | 0.17 (0.02) | 0.07 (0.02) | 0.24 (0.04) | 10.4 (0.8) | -4.4 (0.8) |
| | 90 | 9 | 0.20 (0.02) | 0.04 (0.02) | 0.23 (0.04) | 11.2 (0.8) | -2.2 (0.8) |
| | 90 | 12 | 0.23 (0.02) | -0.00 (0.02) | 0.23 (0.04) | 12.5 (0.8) | -0.5 (0.8) |
| | 90 | 15 | 0.26 (0.02) | -0.03 (0.02) | 0.23 (0.03) | 14.4 (0.7) | 0.6 (0.7) |
| | 90 | 18 | 0.27 (0.02) | -0.10 (0.02) | 0.17 (0.4) | 13.5 (0.7) | 4.5 (0.7) |
| | 90 | 24 | 0.28 (0.02) | -0.13 (0.02) | 0.15 (0.03) | 16.5 (0.7) | 7.5 (0.7) |
| | 90 | 30 | 0.36 (0.02) | -0.18 (0.02) | 0.18 (0.03) | 21.0 (0.7) | 9.0 (0.7) |
| | 90 | -2 | -0.14 (0.02) | -0.21 (0.02) | -0.35 (0.04) | 8.1 (0.74) | -10.1 (0.74) |
| | 90 | -6 | -0.13 (0.02) | -0.17 (0.02) | -0.30 (0.04) | 6.3 (0.74) | -9.3 (0.74) |
| | 90 | -10 | -0.02 (0.03) | -0.33 (0.03) | -0.36 (0.05) | 3.7 (0.88) | -13.7 (0.88) |
| DOPC NAMD | 100 | 0 | 0.0 (0.02) | 0.01 (0.02) | 0.01 (0.04) | -0.5 (0.7) | 0.5 (0.7) |
| | 98 | 0 | 0.05 (0.02) | -0.02 (0.02) | 0.02 (0.04) | 0.9 (0.8) | -0.9 (0.8) |
| | 96 | 0 | 0.05 (0.02) | 0.05 (0.02) | 0.10 (0.04) | 2.4 (0.8) | -2.4 (0.8) |
| | 94 | 0 | 0.09 (0.02) | 0.08 (0.02) | 0.17 (0.04) | 4.7 (0.7) | -4.7 (0.7) |
| | 92 | 0 | 0.18 (0.02) | 0.16 (0.02) | 0.34 (0.04) | 7.1 (0.7) | -7.1 (0.7) |
| | 90 | 0 | 0.17 (0.02) | 0.16 (0.02) | 0.33 (0.04) | 7.3 (0.7) | -7.3 (0.7) |
| POPE Gromacs | 100 | 0 | 0.24 (0.03) | -0.18 (0.03) | 0.06 (0.05) | 0.7 (0.9) | -0.7 (0.9) |
| | 98 | 0 | 0.23 (0.03) | -0.16 (0.03) | 0.06 (0.05) | 0.8 (0.8) | -0.8 (0.8) |
| | 96 | 0 | 0.23 (0.03) | -0.09 (0.03) | 0.14 (0.05) | 3.8 (0.9) | -3.8 (0.9) |
| | 94 | 0 | 0.30 (0.03) | -0.10 (0.03) | 0.20 (0.05) | 5.9 (0.9) | -5.9 (0.9) |
| | 92 | 0 | 0.30 (0.03) | -0.08 (0.03) | 0.21 (0.05) | 7.1 (0.9) | -7.1 (0.9) |
| | 90 | 0 | 0.34 (0.03) | -0.04 (0.03) | 0.30 (0.05) | 9.8 (0.8) | -9.8 (0.8) |
| POPC fixed area Gromacs | 100 | 0 | 0.22 (0.03) | -0.25 (0.03) | -0.02 (0.05) | 0.4 (0.9) | 0.6 (0.9) |
| | 90 | 0 | 0.01 (0.02) | -0.26 (0.02) | -0.25 (0.04) | 12.4 (0.81) | -2.3 (0.81) |

**Table S4:** Lipid chemical activity ($\Lambda_{\text{out}}^{\text{end}}$) and area-per-lipid ($\text{a}_{\text{out}}^{\text{end}}$) in the outer leaflets of vesicles at the breakpoints of MbCD titrations under various applied osmotic tensions. Shown also is the area strain relative to the area per lipid in a symmetric balanced bilayer.

| Applied osmotic tension (mN/m) | $\mathbf{\Lambda_{out}^{end}}$ | $\mathbf{a_{out}^{end}}$ **($\mathbf{nm^2}$)** | Relative areal strain (%) |
| --- | --- | --- | --- |
| -5 | 0.061 ± 0.0051 | 0.735 ± 0.0034 | 16.7 ± 0.54 |
| 0 | 0.043 ± 0.0038 | 0.747 ± 0.0037 | 18.6 ± 0.59 |
| 5 | 0.042 ± 0.0037 | 0.748 ± 0.0037 | 18.7 ± 0.59 |
| 10 | 0.034 ± 0.0029 | 0.755 ± 0.0038 | 19.8 ± 0.60 |
| 15 | 0.032 ± 0.0028 | 0.758 ± 0.0039 | 20.3 ± 0.61 |

Values ± uncertainty propagated from experimental estimates of MbCD concentrations at titration breakpoints

**Table S5:** Neutral plane locations $z_n$ using three different methods labelled 1, 2 and 3 for POPC systems with 100 lipids in the bottom leaflet and varying number of lipids in the top leaflet. Method 1 determines $z_n$ for each leaflet as (2/3) of the leaflet thicknesses shown in **Figures S7A and S7B**, with errors propagated from the leaflet thickness errors. Method 2 inverts **Eq. 24** to calculate a neutral plane position, with errors propagated from **Table S3**. The errors are an estimate with the simplifying assumption of independence between differential stress and bilayer torque. Method 3 is the respective neutral plane locations directly measured for each leaflet from the lateral stretching profiles with errors from bootstrapping.

| # Lipids top | Applied tension mN/m | $z_n$ 1 / Å | | $z_n$ 2 (error) (Å) | $z_n$ 3 / Å | |
| --- | --- | --- | --- | --- | --- | --- |
| | | **Top (error)** | **Bot (error)** | | **Top (error)** | **Bot (error)** |
| 100 | 0 | 13.0 (0.01) | 13.0 (0.01) | | 15.4 (0.3) | 15.8 (0.3) |
| 98 | 0 | 12.9 (0.01) | 13.0 (0.01) | 15.4 (10.2) | | |
| 96 | 0 | 12.9 (0.01) | 13.1 (0.01) | 5 (6.8) | | |
| 94 | 0 | 12.8 (0.01) | 13.1 (0.01) | 11.3 (4.0) | | |
| 92 | 0 | 12.8 (0.01) | 13.2 (0.01) | 15.4 (2.9) | | |
| 90 | 0 | 12.7 (0.01) | 13.2 (0.01) | 14.2 (2.5) | 15.5 (0.5) | 15.7 (0.3) |
| 90 | 3 | 12.6 (0.02) | 13.2 (0.02) | 13.7 (2.3) | | |
| 90 | 6 | 12.4 (0.0) | 12.9 (0.01) | 11.3 (2.2) | | |
| 90 | 9 | 12.3 (0.01) | 12.8 (0.02) | 11.9 (2.5) | | |
| 90 | 12 | 12.1 (0.01) | 12.6 (0.01) | 12.3 (2.6) | | |
| 90 | 15 | 12.0 (0.02) | 12.5 (0.02) | 11.6 (1.9) | | |
| 90 | 18 | 11.9 (0.01) | 12.3 (0.01) | 13.0 (3.2) | | |
| 90 | 24 | 11.5 (0.01) | 12.0 (0.01) | 11.6 (3.6) | | |
| 90 | 30 | 11.3 (0.01) | 11.7 (0.01) | 10.4 (2.2) | | |
| 90 | -2 | 12.8 (0.02) | 13.4 (0.02) | 13.4 (1.9) | | |
| 90 | -6 | 12.9 (0.01) | 13.5 (0.01) | 13.3 (2.2) | | |
| 90 | -10 | 13.1 (0.01) | 13.7 (0.02) | 14.4 (2.4) | | |

**Table S6:** Bilayer area compressibility modulus $K_A$ for the all-atom systems POPC, DOPC and POPE measured with the fluctuation method (**Eq. 21**) and from a linear fit over the tension series run for POPC (**Eq. 20, Table S2**). Error for the fluctuation method was determined using Jackknife blocking and for the tension series from bootstrapping.

| Lipid | fluctuation method (error) | tension series fit (error) |
| --- | --- | --- |
| POPC | 206 (10) mN/m | 241 (8) mN/m |
| DOPC | 236 (12) mN/m | |
| POPE | 244 (18) mN/m | |

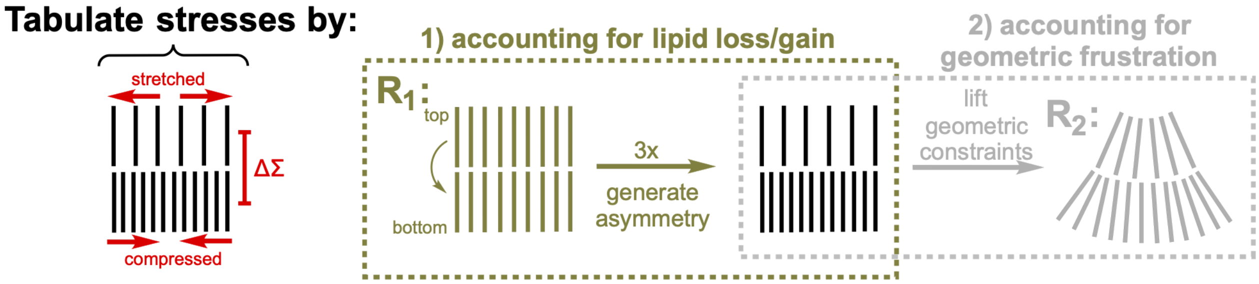


**Figure S1.** The mechanical stresses harbored by a planar number-asymmetric bilayer-of-interest can be tabulated by accounting for lipid loss/gain from the leaflets of the initial symmetric bilayer (state $R_1$, see main text) and by accounting for geometric frustration relative to its preferred curved geometry (state $R_2$, see **Section S1**).

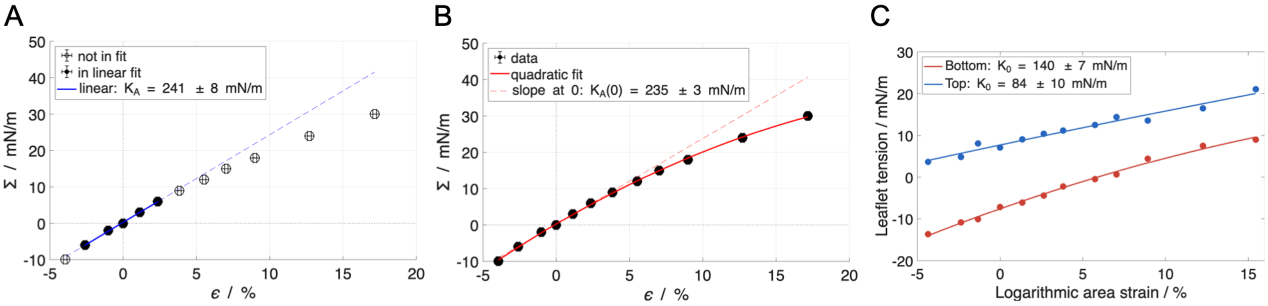


**Figure S2.** Tension versus area strain for the applied tension symmetric (A–B) and asymmetric (C–D) POPC systems. The data points for strain are mean and standard error calculated with blocking. (A) The bilayer area expansion modulus $K_A$ is calculated using a linear fit over the range -6 to 6 mN/m following **Eq. 20** with error from ordinary least squares. (B) The bilayer area expansion modulus $K_A$ is calculated using a quadratic fit between tension and strain with error from ordinary least squares. (C) The leaflet area expansion moduli are calculated using a quadratic fit between tension and logarithmic strain with errors from ordinary least squares.

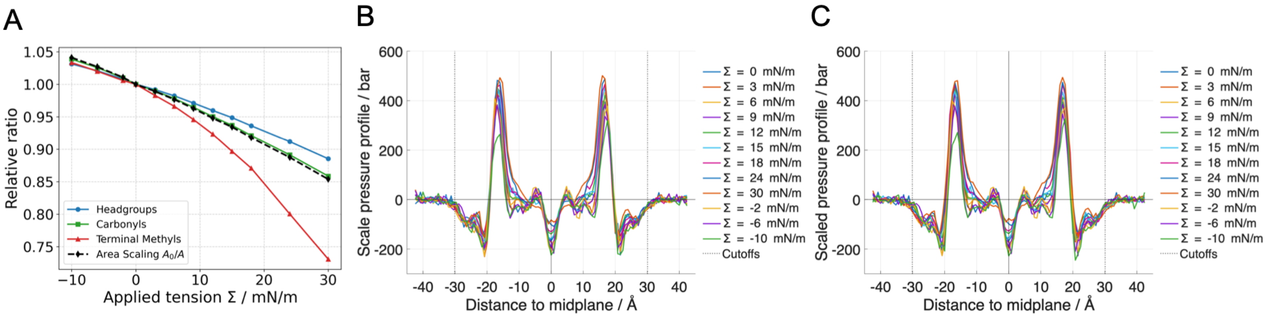


**Figure S3.** (A) Change in thickness relative to midplane for lipid headgroups (blue), carbonyls (green) and terminal methyls (red), as well as relative bilayer area change, versus applied net tension for the POPC 100/100 system. The thickness ratios are $d/d_0 < 1$ for $\Sigma > 0$ due to bilayer thinning with applied net tension, and the area ratio is $A_0/A < 1$ for $\Sigma > 0$ due to bilayer area expansion with applied net tension. (B) Coordinate scaled lateral pressure profiles (bottom) for POPC 100/100, using the phosphate to midplane thickness ratio $d/d_0$. (C) Coordinate scaled lateral pressure profiles for POPC 100/100, using the bilayer area ratio $A_0/A$. Notice the sharper alignment of peaks using the change in bilayer area for scaling instead of the phosphate to midplane thickness.

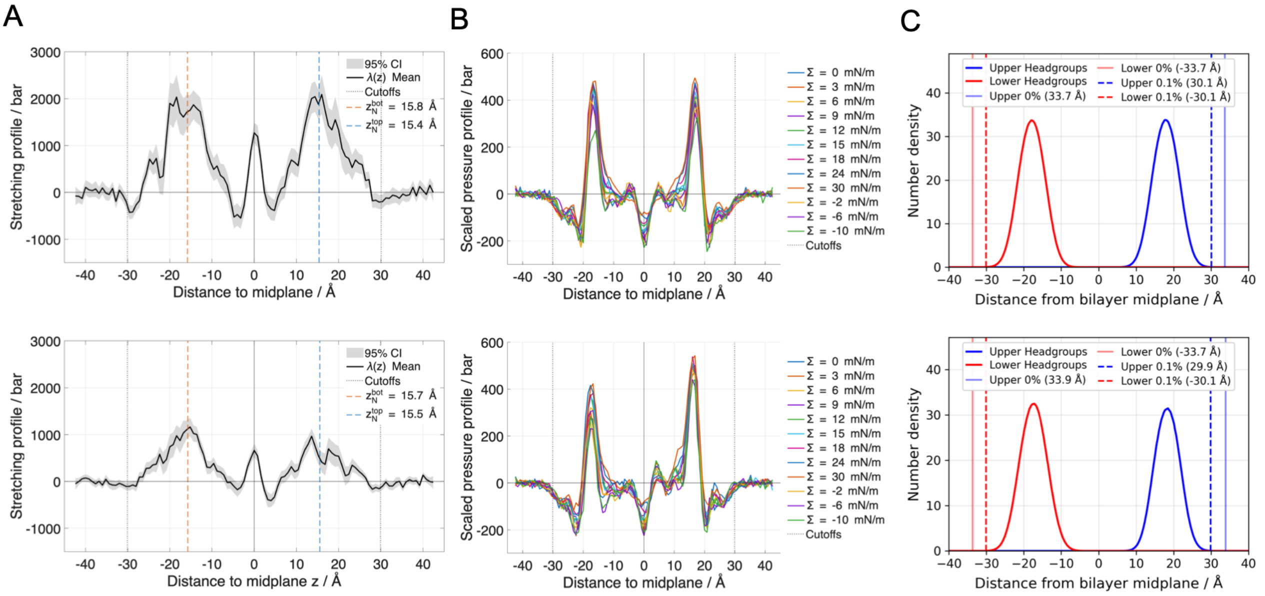


**Figure S4.** Scaled lateral pressure profiles (A) and corresponding lateral stretching profiles (B) of POPC 100/100 (top) and POPC 100/90 (bottom) as a function of distance to bilayer midplane. The black dashed lines indicate the integration cutoffs used for neutral plane calculations. The blue and red dashed lines indicate the positions of the neutral plane in the top and bottom leaflet, respectively. (C) Headgroup number density profiles for POPC 100/100 (top) and POPC 100/90 (bottom) of upper (blue) and lower leaflets (red) as a function of distance from bilayer midplane. Filled in lines indicate the distance from the midplane where headgroup density reaches 0%, dashed lines indicate the distance from midplane where headgroup density reaches 0.1%.

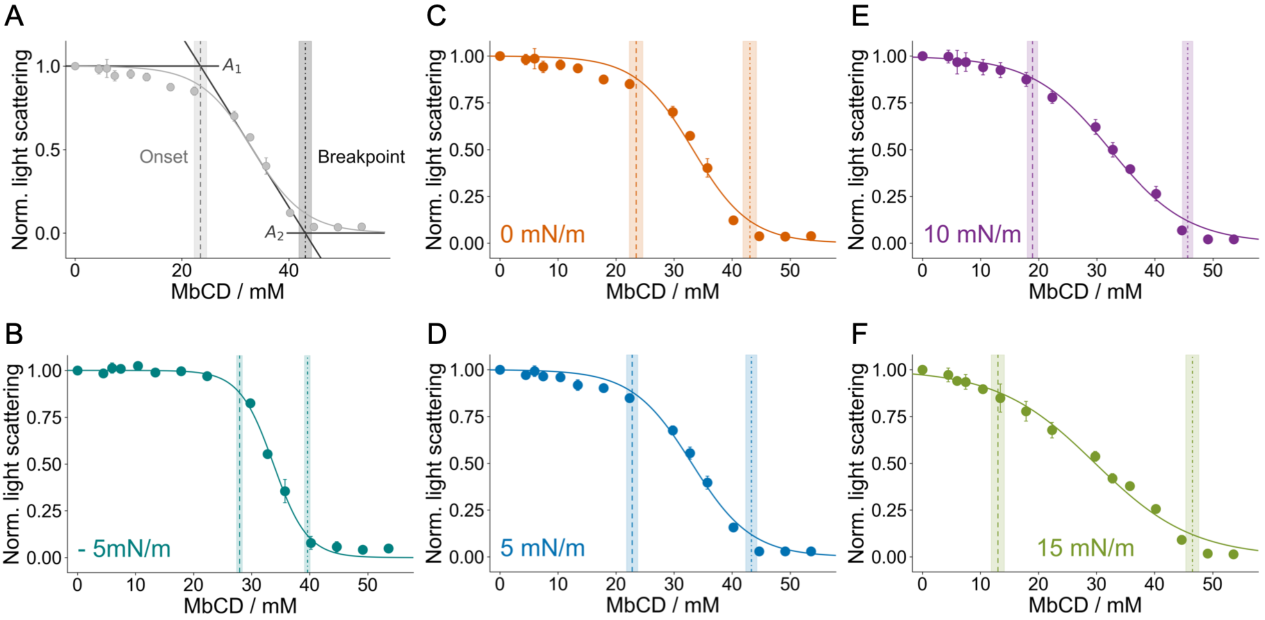


**Figure S5.** (A) Schematic of the Boltzmann fit with fixed plateaus ($A_1 = 1$ and $A_2 = 0$) showing the definition of onset and breakpoint concentration, defined as the intersection between the tangent at the inflection point and the upper or lower plateau. The solubilization curve is plotted as normalized total light scattering against MbCD concentration. (B–F) Individual fits for hypertonic (B), isotonic (C), and hypotonic (D–F) conditions. All data are shown as mean ± SD of three independent replicates where applicable. The onsets and breakpoints are indicated by dashed and dash-dot lines, respectively and shaded bands represent ± SE from the fit.

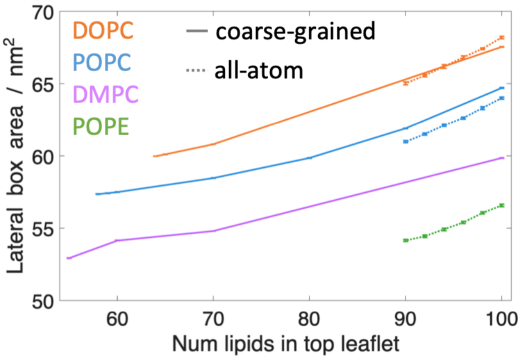


**Figure S6.** Mean lateral simulation box area and standard error from blocking as a function of the number of lipids in the top leaflet for the coarse-grained POPC, DOPC and DMPC systems and the all-atom DOPC, POPC and POPE systems.

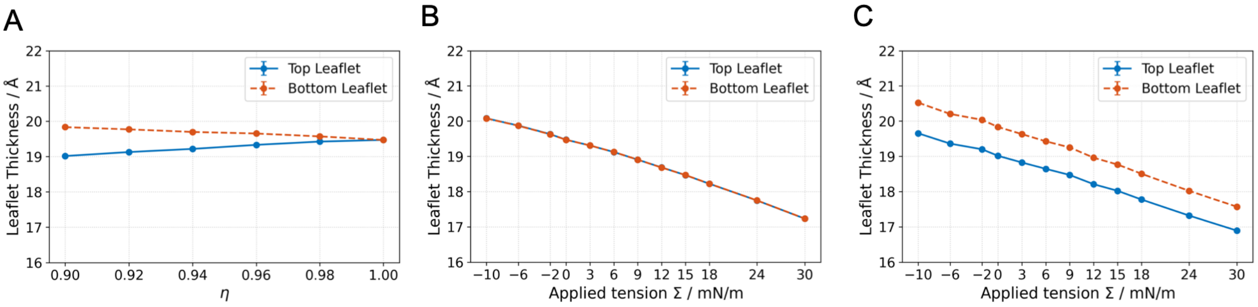


**Figure S7.** (A) Mean leaflet thickness and standard error from blocking as a function of number imbalance $\eta$ for the POPC all-atom trajectories. The overfilled leaflet (100 lipids) is in blue, the underfilled leaflet is in orange. The thickness was calculated as the distance from the bilayer midplane to the average position of the phosphates in each leaflet. (B–C) Mean leaflet thickness and standard error from blocking, calculated as distance from bilayer midplane to average phosphate positions of each leaflet, versus applied net tension for POPC 100/100 (B) and POPC 100/90 (C). The average position of terminal methyls was used as position of the bilayer midplane. Top leaflet in blue and bottom leaflet in orange.

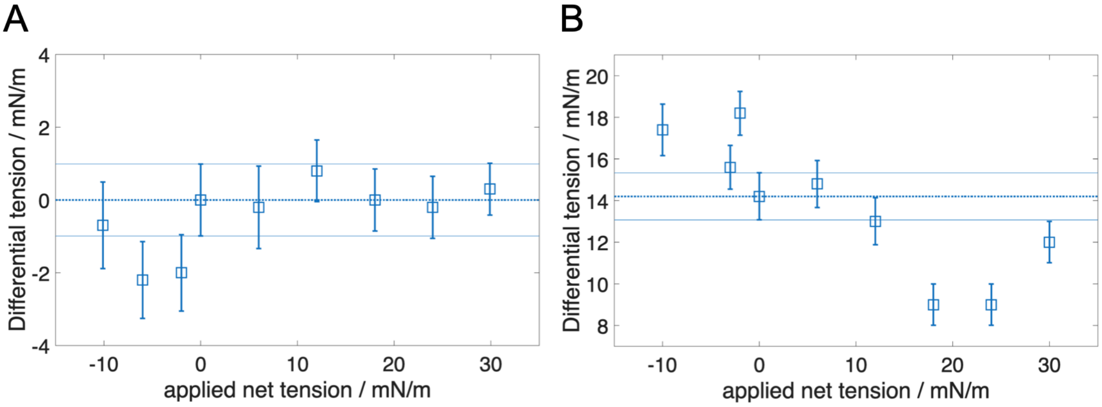


**Figure S8.** Differential tension as a function of applied net tension for the POPC bilayers with 100 (A) and 90 (B) lipids in the top leaflet (**Table S3**).

### References


1. Heinrich V, Svetina S, Zeks B. NONAXISYMMETRIC VESICLE SHAPES IN A GENERALIZED BILAYER-COUPLE MODEL AND THE TRANSITION BETWEEN OBLATE AND PROLATE AXISYMMETRICAL SHAPES. PHYSICAL REVIEW E. 1993;48(4):3112-23. doi: 10.1103/PhysRevE.48.3112. PubMed PMID: WOS:A1993ME59300096.
2. Hossein A, Deserno M. Spontaneous Curvature, Differential Stress, and Bending Modulus of Asymmetric Lipid Membranes. BIOPHYSICAL JOURNAL. 2020;118(3):624-42. doi: 10.1016/j.bpj.2019.11.3398. PubMed PMID: WOS:000511291400011.
3. Park S, Im W, Pastor RW. Developing initial conditions for simulations of asymmetric membranes: a practical recommendation. BIOPHYSICAL JOURNAL. 2021;120(22):5041-59. doi: 10.1016/j.bpj.2021.10.009. PubMed PMID: WOS:000722268900013, NIHMSID: NOV 2021.
4. Varma M, Deserno M. The interplay of composition and mechanics in the thermodynamics of asymmetric ternary lipid membranes. Faraday Discussions. 2024. doi: 10.1039/D4FD00196F.
5. Foley SL, Varma M, Hossein A, Deserno M. Elastic and thermodynamic consequences of lipid membrane asymmetry. EMERGING TOPICS IN LIFE SCIENCES. 2023;7(1):95-110. doi: 10.1042/ETLS20220084. PubMed PMID: WOS:000945828200001, NIHMSID: MAR 2023.
6. Svetina S, Zeks B. Nonlocal membrane bending: A reflection, the facts and its relevance. ADVANCES IN COLLOID AND INTERFACE SCIENCE. 2014;208:189-96. doi: 10.1016/j.cis.2014.01.010. PubMed PMID: WOS:000337779600018.
7. Dobereiner HG, Evans E, Kraus M, Seifert U, Wortis M. Mapping vesicle shapes into the phase diagram: A comparison of experiment and theory. PHYSICAL REVIEW E. 1997;55(4):4458-74. doi: 10.1103/PhysRevE.55.4458. PubMed PMID: WOS:A1997WV24900084.
8. Mallikarjunaiah KJ, Leftin A, Kinnun JJ, Justice MJ, Rogozea AL, Petrache HI, Brown MF. Solid-State 2H NMR Shows Equivalence of Dehydration and Osmotic Pressures in Lipid Membrane Deformation. BIOPHYSICAL JOURNAL. 2011;100(1):98-107. doi: 10.1016/j.bpj.2010.11.010. PubMed PMID: WOS:000286126600012.
9. Petrache HI, Dodd SW, Brown MF. Area per lipid and acyl length distributions in fluid phosphatidylcholines determined by 2H NMR spectroscopy. BIOPHYSICAL JOURNAL. 2000;79(6):3172-92. doi: 10.1016/S0006-3495(00)76551-9. PubMed PMID: WOS:000165749000035.
10. Szente L, Fenyvesi É. Cyclodextrin-Lipid Complexes: Cavity Size Matters. STRUCTURAL CHEMISTRY. 2017;28(2):479-92. doi: 10.1007/s11224-016-0884-9. PubMed PMID: WOS:000394341700024.
11. Anderson TG, Tan A, Ganz P, Seelig J. Calorimetric measurement of phospholipid interaction with methyl-β-cyclodextrin. BIOCHEMISTRY. 2004;43(8):2251-61. doi: 10.1021/bi0358869. PubMed PMID: WOS:000189185700012.
12. Reagle T, Xie YX, Li ZY, Carnero W, Baumgart T. Methyl-β-cyclodextrin asymmetrically extracts phospholipid from bilayers, granting tunable control over differential stress in lipid vesicles. SOFT MATTER. 2024;20(21):4291-307. doi: 10.1039/d3sm01772a. PubMed PMID: WOS:001224874300001, NIHMSID: MAY 2024.
13. Marsh D. Equation of State for Phospholipid Self-Assembly. BIOPHYSICAL JOURNAL. 2016;110(1):188-96. doi: 10.1016/j.bpj.2015.11.012. PubMed PMID: WOS:000367783900011.
14. Kataoka-Hamai C, Kawakami K. Determining the Dependence of Interfacial Tension on Molecular Area for Phospholipid Monolayers Formed at Silicone Oil-Water and Tricaprylin-Water Interfaces by Vesicle Fusion. LANGMUIR. 2021;37(24):7527-35. doi:

10.1021/acs.langmuir.1c01021. PubMed PMID: WOS:000665655100026, NIHMSID: JUN 2021.

15. Kucerka N, Nieh MP, Katsaras J. Fluid phase lipid areas and bilayer thicknesses of commonly used phosphatidylcholines as a function of temperature. BIOCHIMICA ET BIOPHYSICA ACTA-BIOMEMBRANES. 2011;1808(11):2761-71. doi: 10.1016/j.bbamem.2011.07.022. PubMed PMID: WOS:000295242400015.
